# Intermediate monocytes show increased size variability after ex vivo LPS exposure in human blood

**DOI:** 10.64898/2026.12.09.772597

**Authors:** Sairam Pantham, Matthew D. Supple, Murat N Karabacak, Jeremy Goverman, Daniel Irimia, Martin L. Yarmush, Saeed Nazemidashtarjandi

## Abstract

Circulating monocytes comprise functionally distinct subsets that undergo rapid morphologic and transcriptional remodeling during systemic inflammation, but the subset responsible for cell-size heterogeneity and its cellular basis remains unknown. Here, we tested whether endotoxin-induced size heterogeneity originates from a specific monocyte subset. To do so, we left healthy-donor whole blood untreated or exposed for 4 h to lipopolysaccharide (LPS), resolvin D2 (RvD2), or LPS in the presence of RvD2. We integrated analyzer-derived MDW measurements, subset-resolved flow cytometry, and single-cell RNA sequencing of CD14⁺ monocytes. We observed that LPS increased MDW, whereas immediate RvD2 cotreatment attenuated this response. Flow cytometry localized the LPS-associated increase in forward-scatter height variability to intermediate monocytes, with no change in classical monocytes.

Treatment-by-subset analysis showed that the LPS response was largely shared across subsets, with *IDO1*, *TNIP3*, *EBI3*, *IL12B*, and *SLAMF7* increased and NGFR, HSPA4L, and HBEGF decreased in all three, and no gene restricted to a single subset. Gene-set enrichment linked LPS-treated intermediate monocytes to bacterial and viral responses, cytokine signaling, inflammation, leukocyte activation, and migration. RvD2 cotreatment attenuated the morphologic response, returned most LPS-regulated genes toward untreated levels (less completely in intermediate monocytes), and redistributed immune and metabolic and mitochondrial programs, providing a subset-resolved framework for understanding MDW and nominating candidate genes, including the ion channels *KCNJ2* and *P2RX4*, for functional validation.

## Introduction

Monocytes are highly adaptable circulating sentinels that respond rapidly to infection and tissue damage. Upon encountering microbial products or injury-derived signals, they remodel their transcriptional and functional states, release inflammatory mediators, clear microbes and cellular debris, and migrate into tissues, where they can differentiate into macrophages (1, 2, 3). This adaptability is essential for clearing infection and supporting tissue repair. However, when monocyte activation becomes systemic or prolonged, monocyte responses can also contribute to immune dysfunction. In bacterial sepsis, patient studies have identified monocyte states characterized by strong innate activation, reduced antigen-presentation capacity, and immunosuppressive reprogramming (4,5). Major burn injury is a different, initially sterile insult that produces similarly extensive immune disruption: leukocyte transcription is rapidly and persistently remodeled, and early reductions in monocyte HLA-DR expression and cytokine responsiveness are associated with subsequent infection (6,7). Together, these observations place monocytes at the center of the evolving host response to both infection and severe tissue injury and provide a strong rationale for tracking changes in their state over time.

These changes in monocyte state also leave a measurable morphological signature. Monocyte distribution width (MDW) is an automated, complete blood count-derived parameter that quantifies variability in monocyte cell volume, providing a rapid measure of monocyte size heterogeneity (8). Large prospective studies in emergency-department populations have shown that MDW is elevated in patients with infection and sepsis and improves early recognition when interpreted alongside white blood cell count or clinical assessment (9,10). Its diagnostic performance has also been compared directly with established inflammatory biomarkers. Prospective studies found MDW to perform comparably to C-reactive protein (CRP) and procalcitonin (PCT), while a multicenter European study showed that MDW combined with white blood cell count performed similarly to CRP and better than PCT for sepsis detection (11,12). Because MDW can be reported with a routine blood cell differential on compatible hematology analyzers, it provides this information without requiring a separate biomarker assay. This accessibility makes MDW particularly attractive for repeated monitoring in clinical settings where systemic inflammation evolves over time, as commonly occurs after major burn injury.

The value of MDW as a longitudinal measure became clearer in our study of patients recovering from major burn injury. MDW rose rapidly during the first week after injury and subsequently followed the clinical course, gradually returning toward the healthy range in survivors while remaining elevated in non-survivors. Higher MDW values were associated with larger burns, preceded documented bloodstream or respiratory infections by 1-3 days, and decreased following burn-wound excision but not after autograft or allograft procedures (13). In subsequent *ex vivo* studies, LPS increased MDW in healthy-donor blood, whereas the specialized pro-resolving lipid mediator Resolvin D2 (RvD2) rapidly reduced LPS-induced MDW and restored elevated MDW in blood samples from patients with burn injuries toward the normal range. RvD2 treatment also reduced inflammatory cytokine production and shifted the monocyte population away from intermediate monocytes and toward the classical subset (14). Together, these findings suggested that monocyte size heterogeneity is a regulated feature of the inflammatory response and implicated intermediate monocytes in this process. However, changes in subset abundance alone could not determine which monocyte population directly generates the increased size heterogeneity or identify the transcriptional programs underlying its induction and resolution.

We hypothesized that LPS-associated changes in MDW coincide with increased size variability in a particular monocyte subset and that immediate RvD2 cotreatment attenuates both responses. To test this hypothesis, we combined analyzer-derived MDW, subset-resolved flow cytometry, and single-cell RNA sequencing of CD14-enriched monocytes from healthy-donor whole blood. LPS increased MDW, RvD2 cotreatment attenuated it, and the matching rise in FSC-H variability localized to intermediate monocytes. Their transcriptional response to LPS largely overlapped with that of the other two subsets (classical and nonclassical monocytes), with no genes restricted to a single subset, and RvD2 reversed most of it. Pathway analysis additionally implicated NADH metabolism and mitochondrial protein targeting in the difference between LPS and LPS + RvD2. These findings identify intermediate monocytes as the monocyte subset showing LPS-induced size heterogeneity and nominate candidate genes and pathways for testing its molecular basis and its modification by pro-resolving signaling.

## Results

### Immediate RvD2 cotreatment attenuates the LPS-associated increase in MDW

To confirm that our experimental conditions reproduced the MDW response observed previously (14), whole blood from healthy donors (n = 2) was left untreated or exposed to lipopolysaccharide (LPS; 10^4^ endotoxin units (EU)/mL), resolvin D2 (RvD2; 5 μM), or LPS followed immediately by RvD2. After 4 hours of incubation at 37 °C, we measured MDW using a Beckman Colter hematology analyzer (**Fig. 1A**). Both donors showed a similar MDW response. MDW remained near 15 in untreated and RvD2-treated samples, while LPS increased MDW above 20.0, a cutoff frequently evaluated in studies of MDW for early sepsis screening (12). When RvD2 was added immediately after LPS, MDW remained near baseline and comparable to untreated samples (**Fig. 1B**). These observations further corroborated our previous findings and established the experimental conditions used for subsequent analyses of monocyte subsets and transcriptional states.

**Figure 1.**
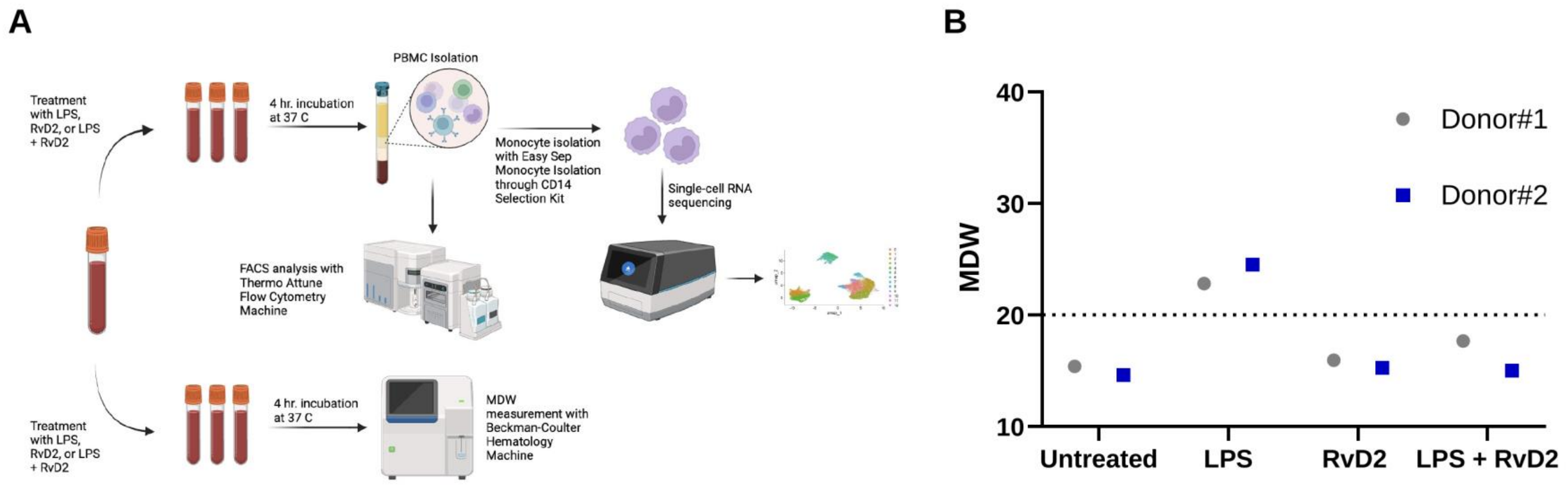
LPS elevates monocyte distribution width in ex vivo-treated human whole blood. (A) Schematic of the paired whole-blood treatment design and downstream analyses. Whole blood was left untreated or treated with LPS (10⁴ EU/mL), RvD2 (5 µM), or LPS followed immediately by RvD2 for 4 h at 37°C. Blood from two donors was analyzed for MDW using a hematology analyzer, and CD14⁺ monocytes from the same donors were isolated for single-cell RNA sequencing. An independent cohort of five donors underwent PBMC isolation and flow-cytometric analysis of monocyte subsets and cell-size heterogeneity. (B) MDW measurements from paired samples obtained from the two donors across the four treatment conditions. LPS increased MDW above 20, a cutoff commonly evaluated for early sepsis screening, in both donors, whereas immediate RvD2 cotreatment reduced the LPS-associated elevation. Individual donor values are shown.

### LPS-induced size heterogeneity is concentrated within intermediate monocytes

To determine which monocyte subset accounted for the observed change in size heterogeneity, we exposed whole blood from healthy donors (n = 5; each donor represented across all treatment conditions) to the same conditions described above. We then isolated peripheral blood mononuclear cells (PBMCs) and analyzed them by flow cytometry, using forward scatter height (FSC-H) as a surrogate measure of relative cell size. We identified classical, intermediate, and nonclassical monocytes based on CD14 and CD16 expression using a standardized gating strategy (**Supplementary Fig. 1**). We then calculated the coefficient of variation of FSC-H (FSC-H CV) for the total monocyte population and within each subset (**Fig. 2B-D**).

**Figure 2.**
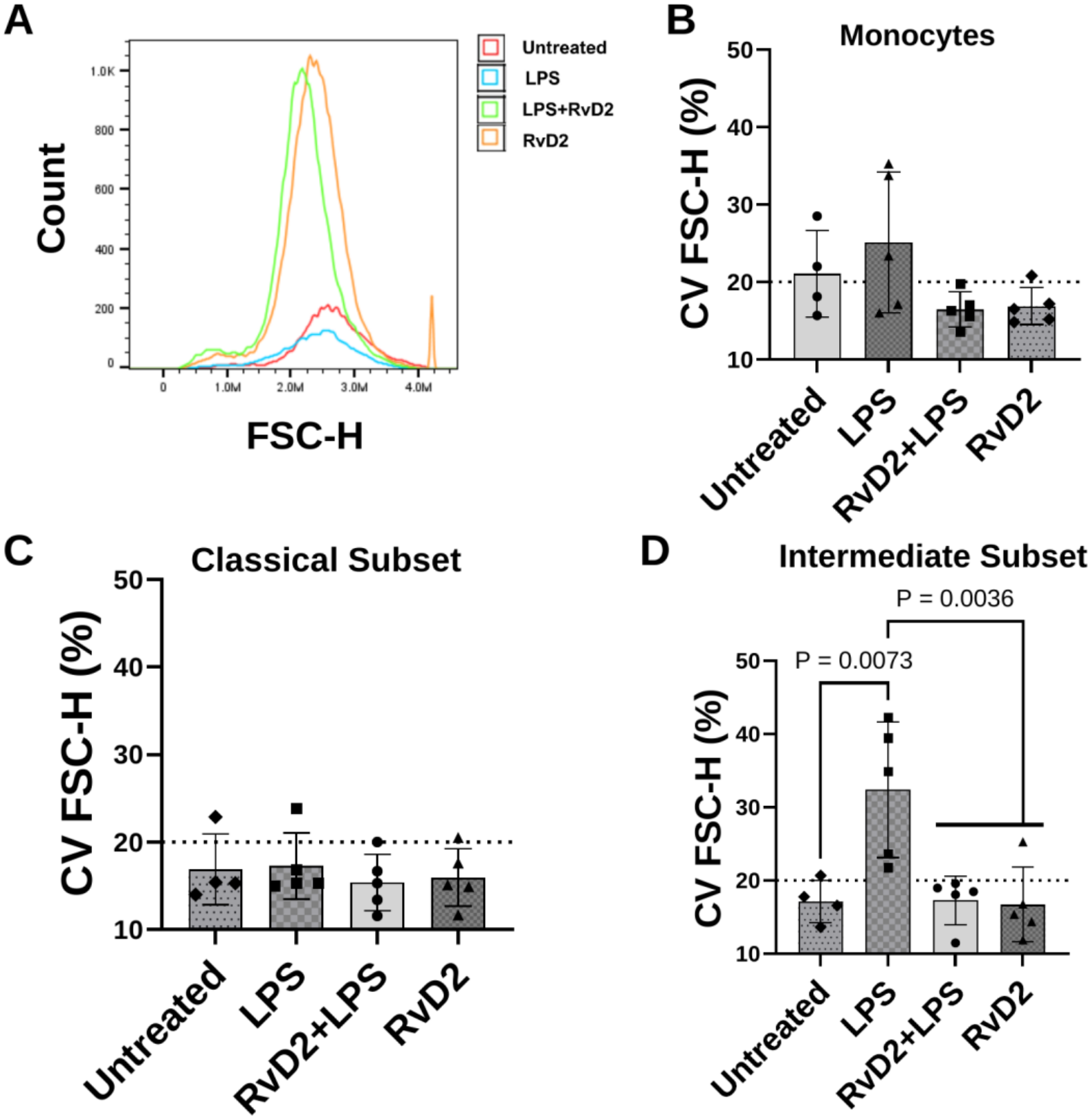
LPS increases cell-size heterogeneity in intermediate monocytes. (A) Representative distributions of forward-scatter height (FSC-H) in total monocytes from untreated, LPS-treated, RvD2-treated, and LPS + RvD2-treated whole blood. FSC-H was used as a surrogate measure of relative cell size, and its coefficient of variation (CV) was used to quantify cell-size heterogeneity. (B) FSC-H CV in the total monocyte population across treatment conditions. LPS modestly increased the CV, which was lower in RvD2-treated and LPS + RvD2-treated samples. (C) Classical monocytes showed no significant differences in FSC-H CV across treatment conditions. (D) LPS increased FSC-H CV in intermediate monocytes, and immediate RvD2 cotreatment significantly reduced this increase. Data were obtained from five biologically independent donors using a paired experimental design. Individual donor values and adjusted pairwise P values are shown. One-way ANOVA with Tukey’s multiple-comparison test was used for comparison. Each data point represents one donor.

Across the total monocyte population, we observed a modest increase in FSC-H CV after LPS stimulation, with levels returning toward untreated levels when RvD2 was added (**Fig. 2B**). Interestingly, classical monocytes, the dominant subset, showed no change in FSC-H CV across treatment conditions (**Fig. 2C**). In stark contrast, intermediate monocytes exhibited a significant increase in FSC-H CV after LPS stimulation compared with untreated samples (one-way ANOVA with Tukey’s test, adjusted P = 0.0073). RvD2 cotreatment significantly attenuated this increase (adjusted P = 0.0036), returning FSC-H CV to values similar to those observed in untreated samples (**Fig. 2D**). Nonclassical monocytes were detected at low frequencies across donors, precluding a reliable assessment of size heterogeneity within this subset. Thus, the LPS-induced increase in monocyte size heterogeneity was concentrated within the intermediate subset and was significantly attenuated by RvD2.

### Single-cell transcriptomic profiling links the LPS-associated state to intermediate monocytes

After identifying intermediate monocytes as the subset in which LPS increased cell-size heterogeneity, we used single-cell RNA sequencing to determine whether this morphological response was accompanied by a distinct transcriptional state. We isolated CD14⁺ monocytes from treated whole blood from the same two healthy donors used for MDW analysis. We generated eight libraries, representing untreated, LPS, RvD2, and LPS + RvD2 conditions from each donor. After quality-control filtering, cells with more than 4,000 detected features or greater than 10% mitochondrial transcripts were excluded from downstream analysis (**Supplementary Fig. 2**). The first 20 principal components were retained for dimensionality reduction and graph-based clustering (**Supplementary Fig. 3A**). We then applied Harmony integration to reduce variation between donor 1 and donor 2. Comparison of the datasets before and after integration showed reduced sample-associated separation while preserving treatment-related transcriptional structure (**Supplementary Figs. 3C and 4A, B**). In particular, LPS-treated cells remained transcriptionally distinct from untreated and RvD2-treated cells after integration, indicating that their separation was associated primarily with treatment rather than sample origin **(Supplementary Fig. 4B)**.

To distinguish the monocyte cluster, we manually annotated monocyte subsets (classical, intermediate, and nonclassical) using coordinated marker expression rather than any single transcript. Intermediate monocytes localized to regions characterized by *CTSB*, *MYL6*, and *CCR5* expression (15), whereas *FCGR3A* marked the nonclassical compartment (**Supplementary Fig. 5**). We assigned the remaining monocytes to the classical subset. Projection of these subset identities onto the treatment-integrated UMAP showed that intermediate monocytes localized predominantly within the LPS-associated region. In contrast, nonclassical monocytes were found mainly in regions occupied by untreated and RvD2-treated cells (**Fig. 3A, B**). Thus, the LPS-induced transcriptional state coincided with the monocyte subset that exhibited increased size heterogeneity by flow cytometry. Because LPS can alter the expression of some annotation markers, this overlap is supportive rather than independent confirmation. It provided the rationale for subsequent within-subset differential-expression analysis.

**Figure 3.**
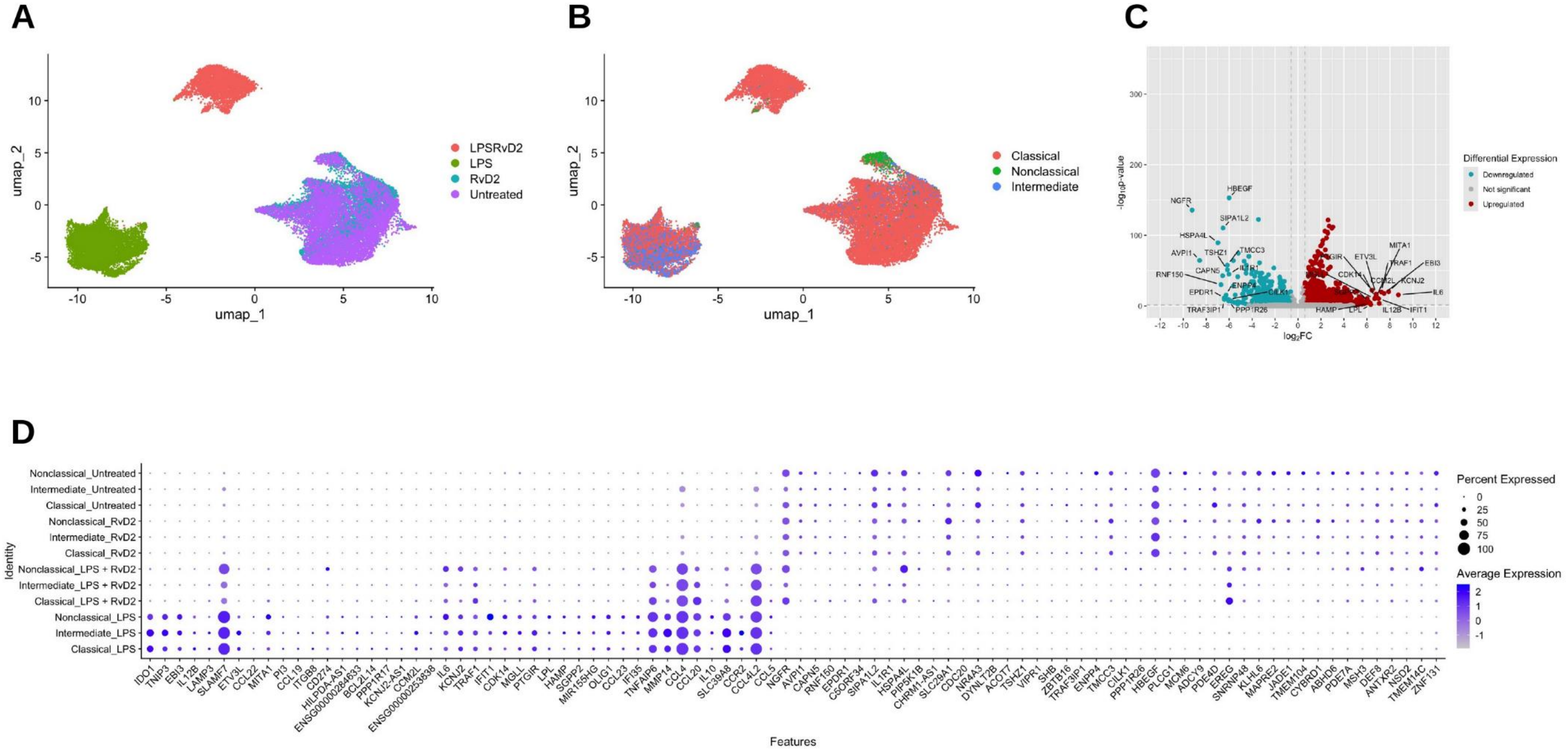
Single-cell RNA sequencing identifies monocyte subsets and the genes up- and downregulated by LPS in each subset. (A) Harmony-integrated uniform manifold approximation and projection (UMAP) of quality-filtered CD14⁺ monocytes from two biologically independent donors across untreated, LPS, RvD2, and LPS + RvD2 conditions (eight libraries in total), colored by treatment. (B) The same UMAP colored by manually annotated monocyte subset. Intermediate monocytes localized predominantly within the LPS-associated region, whereas nonclassical monocytes were found mainly within regions occupied by untreated and RvD2-treated cells. (C) Representative volcano plot of differential expression for LPS-treated versus untreated intermediate monocytes. Genes higher in LPS are shown in red, genes lower in LPS in teal, and nonsignificant genes in grey; dashed lines indicate the fold-change and significance thresholds (|average log₂ fold change| > 0.58, a 50% change, and P < 0.05). Volcano plots for all subsets and comparisons are provided in Supplementary Fig. 6. (D) Dot plot of the 87 genes selected as significantly higher or lower from the volcano plots of each subset, pooled across subsets and comparisons with genes selected more than once shown once, across all 12 treatment-by-subset groups. Genes higher in LPS-treated cells (43; left) and genes lower in LPS-treated cells (44; right) are grouped separately. Dot size represents the percentage of cells expressing each gene, and color represents average expression scaled across the 12 groups. Subset-specific dot plots and a heat map of the same genes are provided in Supplementary Figs. 7 and 8. Data were obtained from two biologically independent donors.

### Within-subset analysis defines genes increased and decreased by LPS

Having linked the LPS-associated state to intermediate monocytes, we next asked which genes define it. We considered genes decreased by LPS alongside those increased by LPS, because both could contribute to the altered state. Within each subset, we compared LPS-treated cells with untreated cells of the same subset, LPS-treated cells with LPS + RvD2-treated cells, and RvD2-treated cells with untreated cells. In intermediate monocytes, LPS changed the expression of many genes in both directions (**Fig. 3C**). *IL6*, *IL12B*, *EBI3*, *ETV3L*, *KCNJ2*, and *MITA1* were among the genes higher in LPS-treated cells, whereas *NGFR*, *HBEGF*, *SIPA1L2*, *HSPA4L*, and *AVPI1* were among those lower. Classical and nonclassical monocytes showed the same bidirectional pattern, with the largest number of differentially expressed genes in classical monocytes and the smallest in nonclassical monocytes (**Supplementary Fig. 6**). RvD2 alone produced comparatively few and smaller changes relative to untreated cells in all three subsets, whereas the comparison of LPS with LPS + RvD2 recovered many of the genes that separated LPS from untreated cells, most clearly in classical monocytes (**Supplementary Fig. 6**).

To compare these genes across all treatment conditions, we selected the genes that were significantly increased or decreased within each subset from volcano plots, pooled them across the three subsets and treatments (genes selected in more than one comparison are shown once), and plotted their expression in all 12 treatment-by-subset groups on a common scale (**Fig. 3D**). In this way, a gene selected in one subset could be compared with the other two subsets and with every other treatment. The set contained 43 genes higher and 44 genes lower in LPS-treated cells. The genes higher in LPS, including *IDO1*, *TNIP3*, *EBI3*, *IL12B*, *SLAMF7*, *ETV3L*, *IL6*, *KCNJ2*, *CCL4*, *CCL20*, and *CCR2*, were expressed in LPS-treated cells of all three subsets and at much lower levels, or not at all, in untreated and RvD2-treated cells. Genes lower in LPS, including NGFR, AVPI1, SIPA1L2, HSPA4L, IL1R1, and HBEGF, showed the opposite pattern: they were highest in untreated and RvD2-treated cells and nearly absent after LPS. Most genes in this set changed across treatments in the same direction in all three subsets, and the subsets differed mainly in magnitude. We found no genes in this set restricted to a single subset, although the small number of donors and the low number of nonclassical cells limit the power of this negative result. **Supplementary Fig. 7** shows the same genes separately for each subset, and **Supplementary Fig. 8** shows them as a heat map.

### RvD2 cotreatment reverses most LPS-associated gene changes

Because RvD2 cotreatment attenuated both MDW and FSC-H variability, we asked whether the LPS-regulated genes followed the same pattern. In LPS + RvD2-treated cells, most genes increased by LPS returned toward the level of untreated cells (**Fig. 3D**). Average expression in LPS + RvD2-treated cells was less than half of that in LPS-treated cells for 32 of the 43 LPS-increased genes in classical monocytes, 38 in intermediate monocytes, and 30 in nonclassical monocytes. Supplementary Table 2 lists the intermediate-monocyte genes whose LPS-induced change was at least 2-fold and was reversed by at least half with RvD2 co-treatment, together with *EREG*. A few genes stayed highly expressed with co-treatment, including *CCL4L2*, *CCL20*, *TNFAIP6*, *TRAF1*, and *IL6*, and *SLAMF7* was still detected in 43% to 84% of LPS + RvD2-treated cells, depending on the subset. Genes decreased by LPS moved in the opposite direction. Their average expression in LPS + RvD2-treated cells was more than 1.5 times that in LPS-treated cells for 44 of 44 genes in classical monocytes, 23 of 44 in intermediate monocytes, and 32 of 44 in nonclassical monocytes; *NGFR* and *HSPA4L* are examples. Recovery in intermediate monocytes was less complete: the median expression of these genes in LPS + RvD2-treated cells was 22% of the untreated level, compared with 46% in classical and 35% in nonclassical monocytes. The LPS + RvD2 groups contained fewer intermediate and nonclassical cells than classical cells, so these comparisons should be interpreted with caution.

*EREG* did not follow this pattern. It was lower in LPS-treated cells than in untreated cells but was highest in LPS + RvD2-treated cells of all three subsets (average expression 2.0 to 2.9, compared with 0.44 or less in the other three conditions). Its expression therefore reflected the combination of LPS and RvD2 rather than a return to baseline.

To examine this relationship gene by gene, we plotted, for each subset, the genes in each subset significantly differentially expressed in LPS-treated cells compared to untreated cells, with the x-axis being the log_2_ fold change in expression between LPS-treated and untreated cells and the y-axis being the log_2_ fold change in expression between LPS + RvD2-treated and LPS-treated cells (**Fig. 4**). In all three subsets, genes were arranged along a diagonal from the upper left to the lower right. Genes increased by LPS fell mainly in the lower-right quadrant, indicating lower expression with RvD2 cotreatment, and genes decreased by LPS fell mainly in the upper-left quadrant, indicating higher expression with RvD2 cotreatment. RvD2 cotreatment therefore generally opposed LPS’s effect. Because LPS-treated cells contribute to both axes, some inverse relationship is expected, and these plots are most useful for identifying the genes with the largest reversal rather than for testing whether reversal occurs.

**Figure 4.**
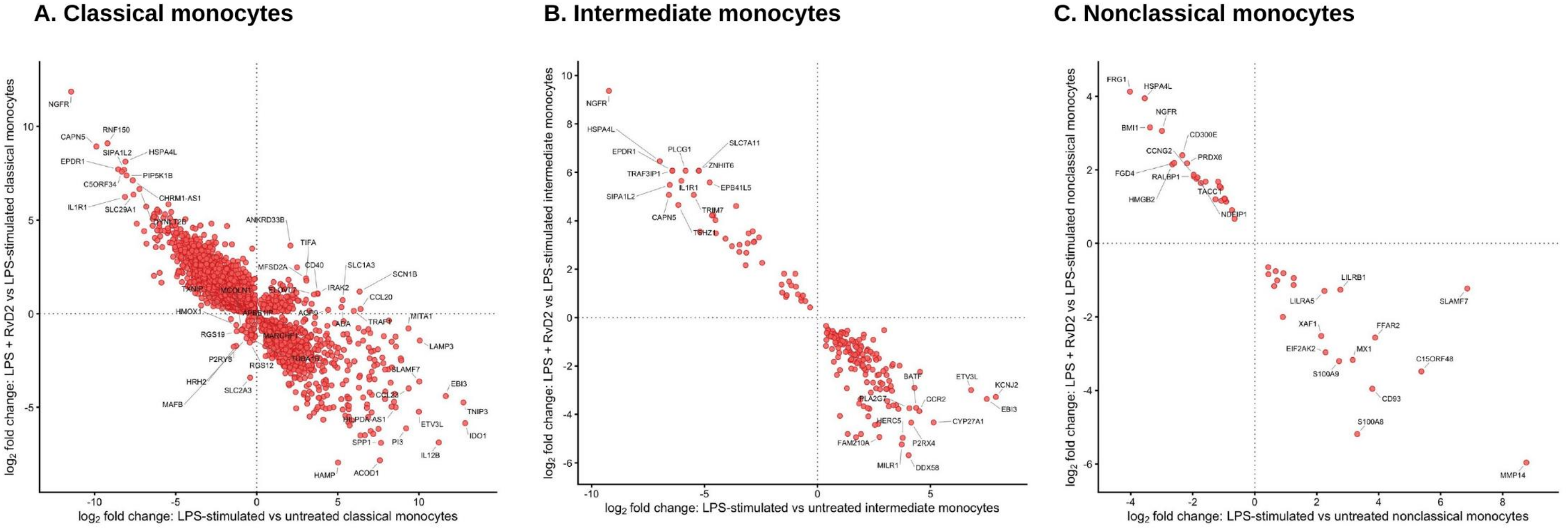
RvD2 cotreatment largely reverses LPS-associated gene changes in each monocyte subset. Response plots for classical (A), intermediate (B), and nonclassical (C) monocytes. For each gene, the x-axis shows the log₂ fold change of LPS-treated versus untreated cells, and the y-axis shows the log₂ fold change of LPS + RvD2-treated versus LPS-treated cells. Genes suppressed by LPS and restored by RvD2 fall in the upper-left quadrant; genes induced by LPS and reduced by RvD2 fall in the lower-right quadrant. Each point represents one gene, and dotted lines indicate zero. Labeled genes are highlighted. Data were obtained from two biologically independent donors.

In classical monocytes, *IDO1*, *IL12B*, *TNIP3*, *EBI3*, *ETV3L*, *ACOD1*, *HAMP*, *SPP1*, *PI3*, *SLAMF7*, *CCL23*, and *LAMP3* were increased by LPS, with expression attenuated by RvD2 (**Fig. 4A**). *NGFR*, *CAPN5*, *RNF150*, *SIPA1L2*, *HSPA4L*, *EPDR1*, *PIP5K1B*, *C5ORF34*, *CHRM1-AS1*, *SLC29A1*, and *IL1R1* were decreased by LPS, with expression increased by RvD2 cotreatment. Classical monocytes also contained a group of genes that were increased by LPS and further increased by RvD2, including *ANKRD33B*, *TIFA*, *MFSD2A*, *CD40*, *SLC1A3*, *SCN1B*, and *IRAK2*, and a smaller group near the origin that was decreased by both treatments, including *MAFB*, *HRH2*, *SLC2A3*, and *P2RY8*.

In intermediate monocytes, the genes most strongly increased by LPS and attenuated by RvD2 cotreatment included *EBI3*, *ETV3L*, *KCNJ2*, and *CCR2*, together with *P2RX4*, *DDX58*, *FAM210A*, *MILR1*, *HERC5*, *CYP27A1*, *PLA2G7*, and *BATF* (**Fig. 4B**). *P2RX4*, *DDX58*, *FAM210A*, and *MILR1* were among those with the largest decreases after co-treatment (log_2_ fold change of about −5 or lower). Genes decreased by LPS treatment and increased by RvD2 cotreatment included *NGFR*, *HSPA4L*, *EPDR1*, *PLCG1*, *SLC7A11*, *TRAF3IP1*, *ZNHIT6*, *EPB41L5*, *SIPA1L2*, *IL1R1*, *CAPN5*, *TRIM7*, and *TSHZ1*, and *NGFR* showed the largest increase (log_2_ fold change above 9).

In nonclassical monocytes, *XAF1*, *EIF2AK2*, and *MX1*, which are interferon-associated, as well as *S100A8*, *S100A9*, *CD93*, *MMP14*, *FFAR2*, *SLAMF7*, *LILRA5*, *LILRB1*, and *C15ORF48*, were increased by LPS and reduced by RvD2 (**Fig. 4C**). *FRG1*, *HSPA4L*, *NGFR*, *BMI1*, *CD300E*, *CCNG2*, *PRDX6*, *FGD4*, *RALBP1*, *HMGB2*, *TACC1*, and *NDFIP1* were decreased by LPS and increased by RvD2. Fewer genes were plotted for nonclassical monocytes, and their fold changes spanned a smaller range than in classical monocytes.

Together, these analyses identified genes that rose with LPS and fell with RvD2, and genes that fell with LPS and rose with RvD2, in parallel with the changes in MDW and FSC-H variability. Most of these genes were shared across subsets, so they do not, on their own, define a program restricted to intermediate monocytes. We therefore next asked which biological processes distinguish LPS-treated intermediate monocytes from untreated and from LPS + RvD2-treated intermediate monocytes.

### GO enrichment identifies an RvD2-sensitive LPS program in intermediate monocytes

To define the biological processes underlying the LPS-associated transcriptional state, we performed gene-set enrichment analysis using genes ranked by differential expression analysis within intermediate monocytes. Positive normalized enrichment scores (NESs) indicated enrichment toward the LPS condition. Compared with untreated cells, LPS-treated intermediate monocytes showed significant enrichment of cytokine-mediated signaling, inflammatory and antiviral defense responses, mononuclear-cell migration, leukocyte adhesion and activation, cytokine production, and immune-effector processes (**Fig. 5A**; NES, 2.00-2.45; adjusted P = 2.91 × 10^-8^ to 4.14 × 10^-5^). Leading-edge genes contributing to these enrichments included inflammatory mediators and signaling components such as *IL6*, *IL1B*, *TNF*, *IL12B*, *IL23A*, *MYD88*, and *TNFAIP3*; antiviral-response genes including *IFIT1*, *ISG15*, *RSAD2, OAS1*, *OAS2*, *OAS3*, *MX1*, and *APOBEC3A*; and migration-associated genes including *CCR2*, *CX3CR1*, *CCL4*, *CCL5*, and *CXCL10*. Several genes that were increased by LPS in the subset-level analyses, including *IDO1*, *EBI3*, *SLAMF7*, and *HAMP*, also contributed to these enriched processes. Of the 486 significant sets in this comparison, 19 had negative NESs, meaning they were lower with LPS (NES, −1.55 to −2.01; adjusted P = 0.00035–0.049; Supplementary Table 1). Eight of the 19 related to microtubule organization, polymerization, or depolymerization (the leading edges included *TRAF3IP1*), and the remainder included positive regulation of epithelial cell migration (*PLCG1*, *EPB41L5*, *HBEGF*), cell redox homeostasis, mitochondrial ribosome assembly, nucleophagy, and detection of external stimulus (*NGFR*); *SLC7A11* was a leading-edge gene of one lowered set, adult behavior. In contrast, *P2RX4* and *KCNJ2* sat in sets that were higher with LPS: *P2RX4* in 64 sets, including leukocyte and mononuclear cell migration, chemotaxis, and calcium-mediated signaling, and *KCNJ2* in 16 sets, including metal ion transport, ion homeostasis, and response to mechanical stimulus (**Supplementary Table 1**).

**Figure 5.**
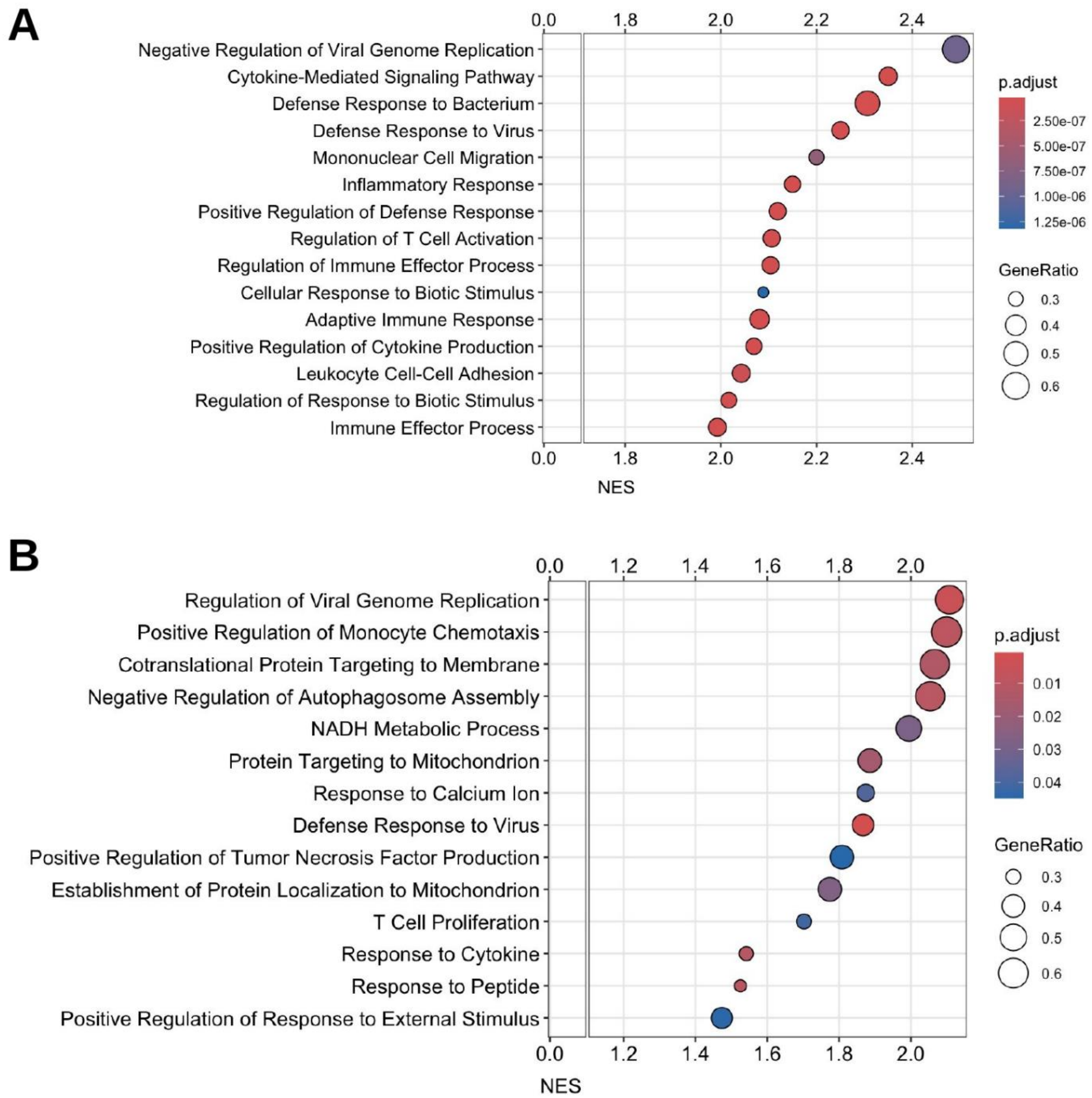
GO enrichment identifies an RvD2-sensitive LPS-associated program in intermediate monocytes. Gene set enrichment analysis (GSEA) was performed using genes ranked in descending order by log₂ fold change from differential-expression analyses restricted to intermediate monocytes. Positive normalized enrichment scores (NESs) indicate enrichment toward the LPS condition in both comparisons. (A) Compared with untreated intermediate monocytes, LPS-treated intermediate monocytes showed significant enrichment of biological processes associated with cytokine-mediated signaling, inflammatory and antiviral defense responses, mononuclear-cell migration, leukocyte adhesion and activation, cytokine production, and immune-effector function. (B) Compared with LPS + RvD2-treated intermediate monocytes, LPS-treated intermediate monocytes showed preferential enrichment of processes associated with regulation of viral genome replication, antiviral defense, monocyte chemotaxis, autophagosome-assembly regulation, cotranslational protein targeting to membranes, NADH metabolism, calcium responses, mitochondrial protein targeting and localization, and responses to cytokines and peptides. Dot position represents NES, dot color represents the adjusted P value, and dot size represents GeneRatio. Representative nonredundant Gene Ontology biological-process terms with adjusted P < 0.05 are displayed; complete enrichment results are provided in Supplementary Table 1. Data were obtained from two biologically independent donors.

We next compared LPS-treated intermediate monocytes with their LPS + RvD2-treated counterparts to identify processes preferentially enriched under LPS stimulation alone. Representative nonredundant processes included regulation of viral genome replication, antiviral defense, positive regulation of monocyte chemotaxis, regulation of autophagosome assembly, cotranslational protein targeting to membranes, calcium-responsive signaling, NADH metabolism, mitochondrial protein targeting and localization, and responses to cytokines and peptides (**Fig. 5B**; NES, 1.55-2.09; adjusted P = 0.0013-0.040). Genes including *CCR2*, *CX3CR1*, *CXCL10*, *CCL5*, *PLA2G7*, and *MOSPD2* drove the chemotaxis enrichment, whereas *IFIT1*, *ISG15*, *RSAD2*, *OAS1-3*, *OASL*, *MX1*, *MAVS*, and *APOBEC3A* contributed to the antiviral component. Genes involved in carbohydrate and NADH metabolism, including *HK2*, *HK3*, *PFKP*, *PFKL*, *TPI1*, *GPD2*, and *PCK2*, supported the metabolic processes. Multiple components of the *TOMM* and *TIMM* mitochondrial-import systems, along with *SAMM50*, *MFN2*, *FIS1*, *PARL*, and *PRKAA1*, contributed to mitochondrial targeting. The leading edges of the cytokine- and peptide-response gene sets also included *SPP1*, *CHI3L1*, and *LILRB1*. RvD2 treatment alone yielded no significantly enriched GO biological processes relative to untreated intermediate monocytes at an adjusted P-value threshold of 0.05 (complete results are provided in Supplementary Table 1).

Together, these contrasts distinguished the broad response induced by LPS from the processes differentiating LPS alone from immediate RvD2 cotreatment. Relative to untreated intermediate monocytes, LPS positively enriched biological processes associated with bacterial and viral responses, cytokine signaling and production, inflammation, leukocyte activation, immune-effector function, and mononuclear-cell migration. In the direct LPS-versus-LPS + RvD2 comparison, viral-response, cytokine-response, and monocyte-chemotaxis processes were also enriched toward LPS alone. This comparison additionally identified NADH metabolism, mitochondrial protein targeting and localization, co-translational protein targeting to the membrane, and regulation of autophagosome assembly, none of which was significantly enriched in the LPS-versus-untreated comparison. Thus, the two contrasts shared several immune-response processes but differed in their representation of metabolic and organellar programs.

## Discussion

In this study, we identify intermediate monocytes as the subset most closely associated with the LPS-induced increase in monocyte size heterogeneity. By integrating analyzer-derived MDW measurements, subset-resolved flow cytometry, and single-cell transcriptomic profiling, we show that increased heterogeneity does not reflect a uniform morphological change across monocytes; instead, it coincides with an LPS-associated transcriptional program in intermediate monocytes that was largely shared with the other subsets: genes raised or lowered by LPS moved in the same direction in classical, intermediate, and nonclassical monocytes, and no gene was restricted to a single subset. Immediate RvD2 cotreatment reduced LPS-induced size heterogeneity and moved most LPS-regulated genes back toward their untreated levels, although recovery was less complete in intermediate monocytes. The genes and pathways that track with this reversal point to three testable programs, inflammasome-linked ion channels, metabolism and mitochondria, and the cytoskeleton, which we outline below as hypotheses for mechanistic investigation.

The central finding of this study was that LPS increased monocyte size heterogeneity, measured as the coefficient of variation of FSC-H, and that this response was concentrated in intermediate monocytes. Classical monocytes exhibited minimal variation across treatment conditions, whereas LPS significantly increased FSC-H variability within the intermediate subset; this increase was significantly attenuated by immediate RvD2 cotreatment. These findings are consistent with clinical observations that intermediate monocytes are normally the largest circulating monocyte subset and that, among patients with sepsis, they are the only subset that shows a distinct increase in size relative to healthy controls. Increased MDW in these patients was associated with both increased intermediate-monocyte size and changes in monocyte-subset frequencies (16). Our results also align with human experimental endotoxemia studies identifying *CD14*⁺⁺*CD16*⁺ intermediate monocytes as the principal responders to LPS, based on their pronounced induction of *CD11b* and inflammatory cytokine transcripts (17). Moreover, previous work linked LPS-induced MDW to inflammasome-dependent monocyte swelling, although that study did not resolve this response by monocyte subset (18). The present findings extend these observations by localizing LPS-induced size variability to intermediate monocytes and linking this morphological phenotype to an LPS-associated transcriptional program. Intermediate-monocyte remodeling may therefore represent an important cellular contributor to elevated MDW during systemic inflammation, although its causal contribution to MDW in patients requires direct validation.

The transcriptomic analyses showed that most of the LPS response was shared across subsets. The 87 genes selected from volcano plots of the three subsets comprised 43 genes higher and 44 genes lower in LPS-treated cells, and nearly all of them changed in the same direction in classical, intermediate, and nonclassical monocytes, differing mainly in magnitude (**Fig. 3D**). Gene-set enrichment in intermediate monocytes placed the LPS response in conventional TLR4 programs of cytokine signaling and production, inflammation, leukocyte activation, and mononuclear-cell migration (**Fig. 5A**). Enrichment of antiviral processes should not be read as viral recognition in this LPS-only model, because endosomal TLR4 signaling can engage TRAM-TRIF-IRF3 and induce interferon-β (19). We did not find a gene restricted to intermediate monocytes. This is expected, because intermediate monocytes are better viewed as part of a CD14/CD16 continuum than as a discrete lineage (20), and public reference data list few genes as enriched in intermediate monocytes at baseline (21, 22). The subset may therefore differ from the others less in which genes respond to LPS than in how strongly the response is deployed and in the cellular context in which it occurs, including its larger baseline size (16). We accordingly treat the genes discussed below as an LPS-responsive, RvD2-sensitive program present in intermediate monocytes, not as markers of subset identity.

Immediate RvD2 cotreatment reversed most LPS-induced gene changes, consistent with its effect on MDW and FSC-H variability. Recovery of the LPS-lowered genes was weaker in intermediate monocytes, where their median expression in LPS + RvD2-treated cells reached 22% of the untreated level, compared with 46% in classical and 35% in nonclassical monocytes. This may mean that intermediate monocytes are harder to return to baseline, but with two donors and fewer intermediate cells in the cotreated groups we cannot separate biology from sampling. RvD2 is reported to act through GPR18 (23, 24), and in human monocytes it lowers LPS-induced TLR4 expression and, in THP-1 cells, the downstream adaptors MyD88 and TRIF, without significantly affecting TLR2 or TLR3 responses (25). The pathway analysis fits this picture. Gene sets enriched toward LPS alone were led by interferon-stimulated genes (*IFIT1*, *MX1*, *HERC5*, *EIF2AK2*) and by monocyte-chemotaxis genes (*CCR2*, *PLA2G7*, *CX3CR1*) (**Fig. 5B**), and interferon-associated genes were among those most reduced by RvD2: *DDX58* and *HERC5* in intermediate monocytes, and *XAF1, EIF2AK2,* and *MX1* in nonclassical monocytes (**Fig. 4**). Because *IFIT1* amplifies the IRF3-dependent interferon program in LPS-activated human macrophages (26), we read this fall as most likely secondary to reduced receptor-proximal signaling. Our data cannot distinguish direct TRIF-IRF3 signaling from autocrine interferon, and RvD2 did not alter TLR3 responses in earlier work, so these genes are not evidence that RvD2 suppresses TRIF signaling in general. *CCR2* is a chemokine receptor with its highest protein expression on classical monocytes (27), and we consider it with the chemotaxis genes. *PLA2G7* (lipoprotein-associated phospholipase A_2_) and *CYP27A1* (sterol 27-hydroxylase) were also higher with LPS and reduced by RvD2. This is compatible with a role for lipid metabolism in the LPS program in cells where RvD2, itself a lipid mediator, limits size heterogeneity.

Two of the most strongly regulated genes in intermediate monocytes, *P2RX4* and *KCNJ2*, encode membrane proteins that bear on inflammasome biology and cell volume; both were increased by LPS and decreased by RvD2 in intermediate monocytes. Both also sat in leading edges of sets that were higher with LPS in the LPS-versus-untreated enrichment: *KCNJ2* in ion transport and homeostasis sets and in response to mechanical stimulus, and *P2RX4* in monocyte migration, calcium-mediated signaling, and prostaglandin and icosanoid transport (**Supplementary Table 1**). The inflammasome is the most direct route to MDW, because knockout of ASC, caspase-1, or gasdermin D prevented the LPS-induced rise in cell-size variability in THP-1 cells (18). Cell swelling itself activates NLRP3 through a K^+^-dependent step (28), so volume and the inflammasome may act in both directions, and RvD2 has been reported to restrain NLRP3 priming and activation in macrophages (29). *KCNJ2* encodes the inward-rectifier K^+^ channel Kir2.1, which sets the resting membrane potential of LPS-stimulated mouse macrophages; its deletion or block with ML133 lowered *Il1b* and *Il6* expression and improved survival in mouse endotoxemia, and *KCNJ2* expression was higher in monocytes from patients with sepsis (30). *P2RX4* encodes an ATP-gated cation channel that mediates Ca^2+^ entry in human THP-1 monocytes and macrophages (31), although P2X4-deficient mice had worse sepsis outcomes (32). We found no study showing that either channel controls monocyte volume, and the Kir2.1 mechanism in macrophages is metabolic, not osmotic. We therefore treat *KCNJ2* and *P2RX4* as candidate components of an inflammasome-linked program that tracks with MDW and is sensitive to RvD2. The most direct test is whether Kir2.1 or P2X4 inhibition changes FSC-H variability in LPS-treated blood.

Pathway analysis also pointed to a metabolic and mitochondrial component. In the direct LPS versus LPS + RvD2 comparison, NADH metabolism (NES 1.98), mitochondrial protein targeting, SRP-dependent cotranslational targeting, calcium-responsive signaling, and regulation of autophagosome assembly were enriched toward LPS alone (**Fig. 5B**), and none of the NADH, mitochondrial-targeting, cotranslational-targeting, or autophagosome terms was significant against untreated cells. Their leading edges held glycolytic and NADH-linked enzymes (*HK2*, *HK3*, *PFKP*, *PFKL*, *TPI1*, *GPD2*), mitochondrial import components (*TOMM*, *TIMM*, *SAMM50*), and signal-recognition-particle genes. Because TLR4 activation reprograms metabolism in human monocytes (33), these sets suggest higher glycolytic flux and NADH turnover in LPS-treated intermediate monocytes that RvD2 dampens. Glycolysis generates cytosolic NADH, and NAD^+^ is depleted and must be replenished in LPS-activated mouse macrophages (34), so NAD^+^/NADH balance is a plausible point of change. Two genes sit alongside this program but not inside it. *FAM210A*, a mitochondrial protein studied mainly in cardiac muscle (35), rose with LPS and fell with RvD2, yet no enriched term held it. *SLC7A11*, the cystine/glutamate exchanger that feeds glutathione synthesis (36), fell with LPS and rose with RvD2, and sets for cell redox homeostasis (*GCLC*, *GSR*, *TXNRD1*, *PRDX2*) and mitochondrial ribosome assembly were lower with LPS than in untreated cells (Supplementary Table 1). The *SLC7A11* direction differs from reports that LPS induces *Slc7a11* in mouse macrophages (37), which may reflect species, time point, or low transcript counts, and the lower mitochondrial-ribosome signal argues against a simple rise in mitochondrial translation with LPS. Enrichment cannot establish changes in NAD^+^/NADH, respiration, import activity, calcium flux, or autophagic flux, and “negative regulation of autophagosome assembly” does not by itself indicate inhibition of autophagy, so this remains a hypothesis. It is attractive for cell size because protein-synthesis capacity and mitochondrial content generally track with cell size. Measuring glycolysis, respiration, NAD^+^/NADH, mitochondrial mass, and mitochondrially encoded proteins in size-gated intermediate monocytes treated with LPS or LPS + RvD2 would test it.

A smaller group of genes fell with LPS and rose with RvD2: *PLCG1*, *EPB41L5*, *TRAF3IP1*, *CAPN5*, and *SIPA1L2* in intermediate monocytes, together with *NGFR* and *HSPA4L* in all three subsets. Enrichment in the LPS-versus-untreated comparison supports a cytoskeletal reading for part of this group. *PLCG1* and *TRAF3IP1* were detected in fewer than 4% of untreated intermediate monocytes, so their changes rest on few cells. Sets for microtubule organization and polymerization (*TRAF3IP1*) and for epithelial cell migration (*PLCG1*, *EPB41L5*, *HBEGF*) were lower with LPS (Supplementary Table 1), in keeping with the lower tubulin expression and cytoskeletal rearrangement reported in LPS-stimulated macrophages (38). *PLCG1* generates IP_3_ and diacylglycerol, and the related *PLCG2* is required for calcium release and TLR4 endocytosis after LPS (39), so a fall in *PLCG1* could alter calcium handling. Otherwise, evidence for these genes in human monocytes is lacking, and *CAPN5* and *SIPA1L2* fell in no enriched set, so we cannot conclude that LPS changes cytoskeletal organization or calcium signaling in these cells. The idea is still worth testing, because cell shape and volume depend on cortical actin and microtubules and because recovery of the LPS-lowered genes was weakest in intermediate monocytes. Calcium imaging, actin and tubulin staining in size-gated cells, and perturbation of *PLCG1* would test it.

RvD2 did not simply reverse the LPS program. In classical monocytes, *ANKRD33B*, *TIFA*, *MFSD2A*, *CD40*, *SLC1A3*, *SCN1B*, and *IRAK2* were raised by LPS and rose further with RvD2, and *EREG* was highest in LPS + RvD2-treated cells of all three subsets. We did not find published evidence that RvD2 induces any of these genes, and because RvD2 lowers upstream TLR4 signaling (25, 40), a further rise in *TIFA*, *IRAK2*, or *CD40* is not what a purely suppressive effect would predict. TIFA, IRAK2, and CD40 belong to the cytokine-signaling and response-to-bacterium sets of the intermediate-monocyte enrichment, and SLC1A3 and SCN1B to its ion-transport sets (Supplementary Table 1), so most of them are part of the canonical LPS program, and their persistence under RvD2 may mark a feedback state, for example through the cAMP signaling that follows GPR18 engagement (24). *IRAK2* sustains late-phase MyD88 signaling in mouse macrophages (41), and *MFSD2A*, which also appeared in lipid-localization and fatty-acid-transport sets, carries docosahexaenoic acid-containing lysophosphatidylcholine (42). *EREG* encodes an EGFR ligand (43), but its role in monocytes is undefined, and we do not read its rise as a repair program. These changes could instead reflect shifts in cell state, donor effects, or the few cells in the cotreated groups, so they need confirmation in additional donors before we describe them as part of an RvD2 response.

Our data were not designed to identify drug targets, but they suggest where to look and how to test. First, no gene was restricted to intermediate monocytes, so selectivity for this subset is unlikely to come from the target and would more likely come from delivery, such as CD14 CD16-directed carriers. Second, direction matters. Genes raised by LPS and lowered by RvD2 can be tested with inhibitors, whereas genes lowered by LPS and restored by RvD2 (*PLCG1*, *CAPN5*, *SLC7A11*, *NGFR*) would need activators or gene delivery, which are far less developed in monocytes. Among the first group, *KCNJ2* and *P2RX4* have the most accessible pharmacology, including the Kir2 inhibitor ML133 (44) and selective P2X4 antagonists, although ML133 has limited selectivity among Kir2 channels and P2X4 inhibition may worsen sepsis outcome (32). *PLA2G7* has been inhibited clinically with darapladib, which did not reduce cardiovascular events in two phase 3 trials (45, 46), and the dual CCR2/CCR5 antagonist cenicriviroc was tolerated but missed its phase 3 fibrosis endpoint (47), so both are better used here as tools than as candidate therapeutics. Upstream, GPR18 and cAMP signaling, through which RvD2 acts (23, 24), may move several of these genes together. We therefore propose a staged path: (1) test Kir2.1 and P2X4 inhibition on FSC-H variability and MDW in LPS-treated whole blood; (2) measure glycolytic flux, respiration, and NAD^+^/NADH in size-gated intermediate monocytes with and without RvD2; (3) confirm every gene named here at the donor level in additional donors; and (4) use GPR18 antagonism and a cAMP agonist to test whether RvD2 acts through this axis. Whether any approach normalizes MDW, and in which subset, remains to be shown.

These findings raise the possibility that MDW reflects specific monocyte-state transitions, particularly the emergence of an LPS-associated intermediate-monocyte state, rather than solely nonspecific leukocyte stress. Four limitations apply. The model is ex vivo LPS stimulation of healthy-donor blood, so it cannot show that the same state accounts for MDW elevation in sepsis or other diseases. The single-cell data came from two donors at one time point, with cells treated as replicates, so gene-level findings need donor-level confirmation. Subsets were gated and annotated after treatment, so LPS-induced shifts in CD14 or CD16 expression may have moved cells between subsets. FSC-H CV is related to, but not interchangeable with, the volumetric MDW measurement, and the transcriptomic analyses are associative. Larger cohorts, including patients with sepsis, and direct volume measurements are needed to test these links.

## Conclusion

In conclusion, this study identifies intermediate monocytes as the monocyte subset most closely associated with LPS-induced cell-size heterogeneity in an *ex vivo* human whole-blood model, although nonclassical monocytes were too rare to assess. Integration of morphologic, flow-cytometric, and single-cell transcriptomic measurements showed that the LPS response was largely shared across monocyte subsets and that RvD2 cotreatment reversed most of it, with less complete recovery in intermediate monocytes. Immediate RvD2 cotreatment attenuated the LPS-induced morphologic phenotype and redistributed immune, metabolic, and mitochondrial transcriptional programs, although the underlying mechanisms remain to be established. These findings provide a biological framework in which elevated MDW may reflect subset-dependent transitions within the monocyte compartment rather than uniform activation of all circulating monocytes. The genes and pathways that tracked with both the LPS-induced and the RvD2-reversed phenotype, including the inflammasome-linked channels *KCNJ2* and *P2RX4* and the metabolic, mitochondrial, and cytoskeletal candidates identified here, are candidates for functional validation, not established therapeutic targets. Testing them in additional donors and in size-gated intermediate monocytes is the next step toward defining how intermediate-monocyte activation contributes to MDW elevation during systemic inflammation.

## Material and Methods

### Reagents and antibodies

Resolvin D2 (RvD2; Cayman Chemical, Ann Arbor, MI, USA; Cat. No. 10007279) was prepared as a 50 µM stock solution’ in ethanol. Ultrapure lipopolysaccharide from *Escherichia coli* (LPS-EB Ultrapure; InvivoGen, San Diego, CA, USA; Cat. No. tlrl-3pelps) was reconstituted at 5 x 10^6^ endotoxin units (EU)/mL. This LPS preparation is purified by successive enzymatic hydrolysis and phenol-TEA-DOC extraction to remove contaminating lipoproteins, resulting in selective activation of TLR4. Flow-cytometry antibodies were obtained from Thermo Fisher Scientific (Waltham, MA, USA) and included PE-conjugated anti-human CD16 (clone CB16; Cat. No. 12-0168-42), eFluor 450-conjugated anti-human CD14 (clone 61D3; Cat. No. 48-0149-42), APC-conjugated anti-human CD45 (clone HI30; Cat. No. 17-0459-42), and Brilliant Violet 711-conjugated anti-human HLA-DR (clone LN3; Cat. No. 407-9956-42). Nonviable cells were identified using eBioscience Fixable Viability Dye eFluor 780 (Cat. No. 65-0865-14). Human CD14⁺ monocytes were isolated by magnetic positive selection using an EasySep Human CD14 Positive Selection Kit (STEMCELL Technologies, Vancouver, BC, Canada; cat. No. 17858).

### Human blood stimulation and MDW measurement

De-identified whole-blood samples from healthy donors (n = 2) were purchased in K2EDTA collection tubes from Research Blood Components, LLC (Boston, MA, USA) and processed immediately upon receipt. Each donor sample was divided across four treatment conditions: untreated control, RvD2 alone (5 µM), LPS alone (10^4^ EU/mL), or LPS followed immediately by RvD2 (5 µM). Samples were incubated for 4 h at 37°C. MDW was measured before treatment and after the 4-h incubation using a UniCel DxH 900 Hematology Analyzer (Beckman Coulter, Brea, CA, USA). The analyzer automatically calculated MDW as the standard deviation of the volume distribution of circulating monocytes in whole blood, and it was used as a measure of monocyte size heterogeneity.

### PBMC isolation and flow-cytometric analysis

De-identified whole blood from an independent cohort of healthy donors (n = 5) was evaluated using a paired experimental design, with blood from each donor included in every treatment condition. Whole blood was left untreated or exposed to RvD2 alone (5 µM), LPS alone (10^4^ EU/mL), or LPS followed immediately by RvD2 (5 µM), as described for the MDW experiments. Following incubation for 4 h at 37°C, peripheral blood mononuclear cells (PBMCs) were isolated by density-gradient centrifugation using Lymphoprep (STEMCELL Technologies) according to the manufacturer’s instructions.

Isolated PBMCs were stained with Fixable Viability Dye eFluor 780 for 30 min on ice and washed to remove excess dye. Before surface staining, cells were incubated in PBS containing BSA to reduce nonspecific antibody binding. Cells were subsequently immunostained on ice for 30 min in Cell Staining Buffer (BioLegend, San Diego, CA, USA) using 5 µL per sample of each antibody against CD45, CD14, CD16, and HLA-DR. Following staining, cells were washed to remove unbound antibodies and analyzed using a five-laser Cytek Aurora spectral flow cytometer equipped with a plate loader (Cytek Biosciences, Fremont, CA, USA). At least 2 x 10^6^ total events were acquired from each sample to ensure adequate representation of monocytes and their less abundant subsets.

Flow cytometry data were analyzed using FlowJo version 10 (BD Biosciences). After excluding debris, doublets, and nonviable cells, monocytes were identified by CD45, HLA-DR, CD14, and CD16 expression. Monocytes were classified as classical (CD14⁺⁺CD16⁻), intermediate (CD14⁺⁺CD16⁺), or nonclassical (CD14⁺CD16⁺⁺), as illustrated in the gating strategy in Supplementary Fig. 1. Forward-scatter height (FSC-H) was used as a surrogate measure of relative cell size. The coefficient of variation (CV) of FSC-H was calculated in FlowJo for the total monocyte population and each subset to quantify cell-size heterogeneity.

### Single-cell RNA sequencing

Whole blood from the same healthy donors used for MDW measurement (n = 2) was subjected to the four treatment conditions described above: untreated, RvD2 alone, LPS alone, or LPS followed immediately by RvD2. Following incubation for 4 h at 37°C, CD14⁺ monocytes were isolated by magnetic positive selection using the EasySep Human CD14 Positive Selection Kit. Each donor-by-treatment sample was processed separately, resulting in eight samples and eight HIVE CLX devices (Honeycomb Biotechnologies, Waltham, MA, USA). Approximately 20,000 monocytes from each donor-treatment condition were loaded onto a separate HIVE device in a total volume of 1 mL.

Single cells settled into individual HIVE picowells containing beads designed to capture 3′ messenger RNA transcripts. Cell-loaded devices were sealed with a semipermeable membrane and processed sequentially with the kit-provided lysis and hybridization solutions, following the manufacturer’s protocol. Following transcript capture, beads were recovered from each device by centrifugation, and the remaining library-preparation steps were performed in a 96-well plate format. HIVE single-cell RNA-sequencing libraries were sequenced using kit-supplied primers on an Illumina NovaSeq 6000 platform (Illumina, San Diego, CA, USA).

### Single-cell RNA-sequencing quality control and data processing

Demultiplexed FASTQ files were processed using BeeNet software, which is designed for HIVE single-cell RNA-sequencing libraries, to generate gene-by-cell count matrices. We performed a Tier 1 BeeNetPLUS analysis for initial quality assessment and downstream data summaries. Reads were aligned to the human reference genome. Secondary analyses were conducted in R (version 4.5.1) using Seurat (version 5.3.0) (48). Cells with fewer than 300 unique features or more than 4,000 unique features were excluded to remove poor cell captures and potential doublets, respectively. In addition, cells with mitochondrial reads over 10% were excluded to remove potentially dying cells.

Count matrices were then normalized and scaled through SCTransform, analyzed thereafter by principal component analysis (PCA). A corresponding elbow plot revealed 20 significant principal components (PCs), which were then used for downstream clustering analysis (Supplementary Fig. 3A). Prior to clustering, however, batch effects produced by data collection at two separate timepoints were removed by Harmony (Supplementary Fig. 3B-C). Batch corrected data was directly analyzed by clustering and dimensionality reduction.

### Monocyte subset annotation

Monocyte subsets were annotated manually from coordinated marker expression rather than from any single transcript. Cells in regions characterized by *CTSB*, *MYL6*, and *CCR5* expression were assigned to the intermediate subset, cells in the region marked by *FCGR3A* to the nonclassical subset, and the remaining monocytes to the classical subset (Supplementary Fig. 5).

### Differential expression and volcano plots

Differential expression was assessed within each monocyte subset using the Wilcoxon rank sum test for three comparisons: LPS versus untreated, LPS versus LPS + RvD2, and RvD2 versus untreated. Results are shown as volcano plots (Fig. 3C and Supplementary Fig. 6). A gene was considered significantly changed when its average log₂ fold change corresponded to a change of more than 50% in expression (|log₂ fold change| > 0.58) and P < 0.05. Genes meeting these criteria were classified as higher or lower in the first-named condition of each comparison.

### Gene selection, dot plots, and response plots

For the dot plot and heat map (Fig. 3D and Supplementary Figs. 7 and 8), we selected the genes that were significantly upregulated or downregulated within each subset on the volcano plots, pooled them across the three subsets and the treatment comparisons, and kept genes selected in more than one comparison once. This gave 87 genes, 43 higher and 44 lower in LPS-treated cells. Average expression and the percentage of expressing cells were calculated for each gene in each of the 12 treatment-by-subset groups, and average expression was scaled across the 12 groups for display. To examine this relationship gene by gene, we plotted, for each subset, the genes in each subset significantly differentially expressed in LPS-treated cells compared to untreated cells, with the x-axis being the log_2_ fold change in expression between LPS-treated and untreated cells and the y-axis being the log_2_ fold change in expression between LPS + RvD2-treated and LPS-treated cells (**Fig. 4**). Supplementary Table 2 lists the intermediate-monocyte genes with an LPS-induced change of at least 2-fold (|log₂ fold change| ≥ 1), expressed in at least 10% of cells in the higher group, with at least a 10-percentage-point difference in the fraction of expressing cells, and with a reversal index of at least 0.5 (the negative ratio of the log₂ fold change of LPS + RvD2 versus LPS to that of LPS versus untreated, with a pseudocount of 0.05), together with *EREG*.

### Gene set enrichment analysis

Gene set enrichment analysis (GSEA) of Gene Ontology biological processes was performed on the differential-expression results from intermediate monocytes for LPS versus untreated, LPS versus LPS + RvD2, and RvD2 versus untreated. Genes were ranked in descending order by log₂ fold change, and a positive normalized enrichment score (NES) indicated enrichment toward the first-named condition. Gene sets with an adjusted P < 0.05 were considered significant. Fig. 5 shows representative nonredundant terms, and complete results are provided in Supplementary Table 1.

### Statistical analysis

FSC-H CV values from the five paired donors were compared across the four treatment conditions by one-way ANOVA with Tukey’s multiple-comparison test using GraphPad Prism v 11, and adjusted pairwise P values are reported (Fig. 2).

## Acknowledgments

**We thank Beckman Colter** Inc. for access to a DxH900 hematology analyzer and reagents.

## Author Contributions

Sairam Pantham (Formal analysis, Investigation, Data Curation, Writing-Original Draft, Writing-Review & Editing, Visualization), Matthew D. Supple (Review & Editing), Murat N. Karabacak (Review & Editing), Jeremy Goverman (Methodology, Writing—Original Draft, Supervision), and Daniel Irimia (Conceptualization, Methodology, Writing, Review & Editing, Funding acquisition), Martin Yarmush (Conceptualization, Methodology, Writing-Review & Editing, Supervision, Funding acquisition), Saeed Nazemidashtarjandi (Conceptualization, Methodology, Formal analysis, Writing, Original Draft, Writing, Review & Editing, Visualization, Supervision)

## Data Availability Statement

The data that support the findings of this study are available in the Materials and Methods, Results, and/or Supplemental Material of this article.

