## Supporting Information for "Intermediate monocytes show increased size variability after ex vivo LPS exposure in human blood"

Corresponding author: Saeed Nazemidashtarjandi, MGH-Main campus, Shriners Hospital, 51 Blossom St, Boston, MA 02114, Email: snazemidashtarjandi@mgh.harvard.edu

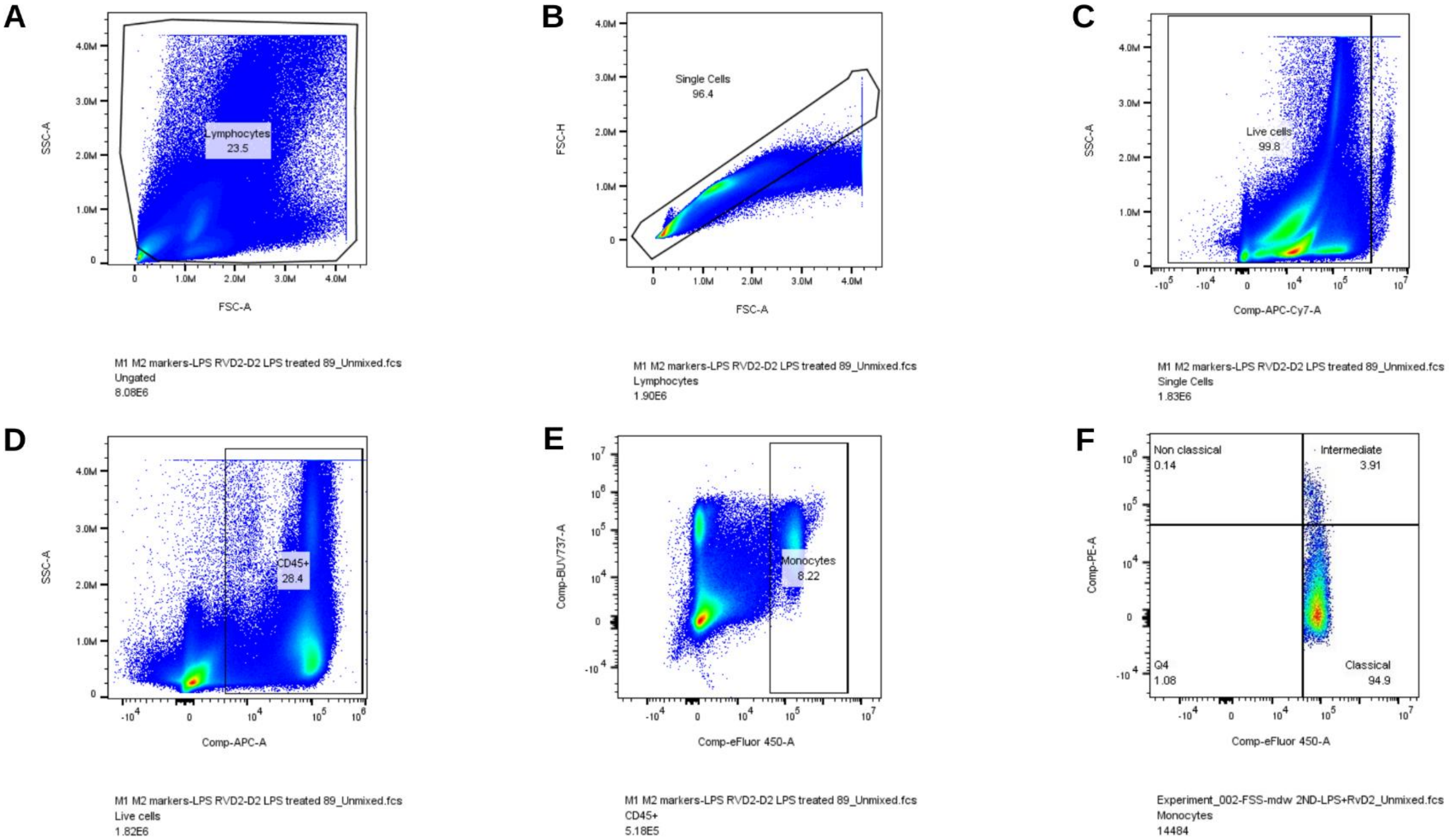


**Supplementary Fig. 1. Sequential flow-cytometry gating identifies viable monocyte subsets from isolated PBMCs.** Representative plots show the gating strategy applied to all samples. (A) Forward-scatter area (FSC-A) versus side-scatter area (SSC-A) was used to identify PBMC events and exclude debris. (B) FSC-A versus forward-scatter height (FSC-H) was used to retain singlet events along the diagonal and exclude aggregates. (C) Viability-dye signal versus SSC-A was used to exclude nonviable cells and retain viable singlets. (D) CD45 expression versus SSC-A was used to identify viable $CD45^{+}$ leukocytes. (E) CD14 and HLA-DR expression was used to identify monocytes within the viable $CD45^{+}$ population. (F) CD14 and CD16 expression separated monocytes into classical ($CD14^{++}CD16^{-}$), intermediate ($CD14^{++}CD16^{+}$), and nonclassical ($CD14^{+}CD16^{++}$) subsets. The gating strategy was applied to samples from five biologically independent donors.

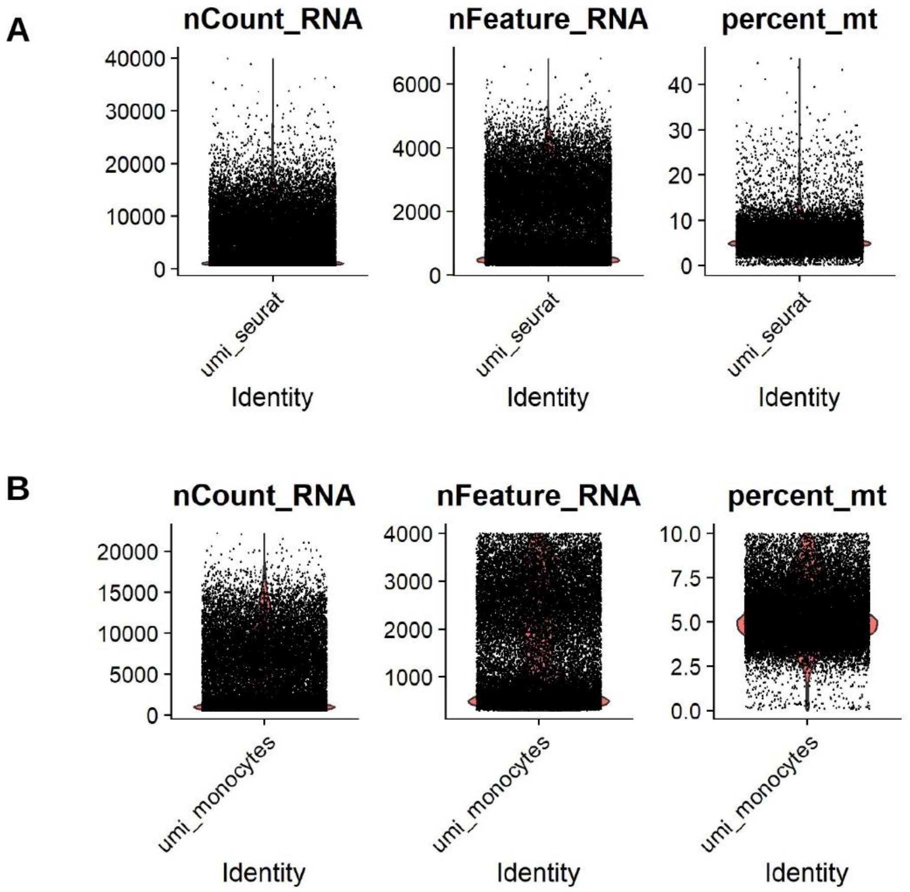



**Supplementary Fig. 2. Quality-control filtering removes cells with high feature counts or mitochondrial transcript content.** Violin plots with overlaid individual-cell values show single-cell RNA-sequencing quality-control metrics across the eight libraries generated from two biologically independent donors. nCount_RNA represents the total RNA count per cell, nFeature_RNA represents the number of unique genes detected per cell, and percent_mt represents the percentage of transcript counts assigned to mitochondrial genes. (A) Distributions of the three quality-control metrics before filtering. (B) Distributions after exclusion of cells with fewer than 300 or more than 4,000 detected genes or greater than 10% mitochondrial transcript counts. Cells retained for downstream analysis therefore had nFeature_RNA of 300 to 4,000 and percent_mt ≤10%.

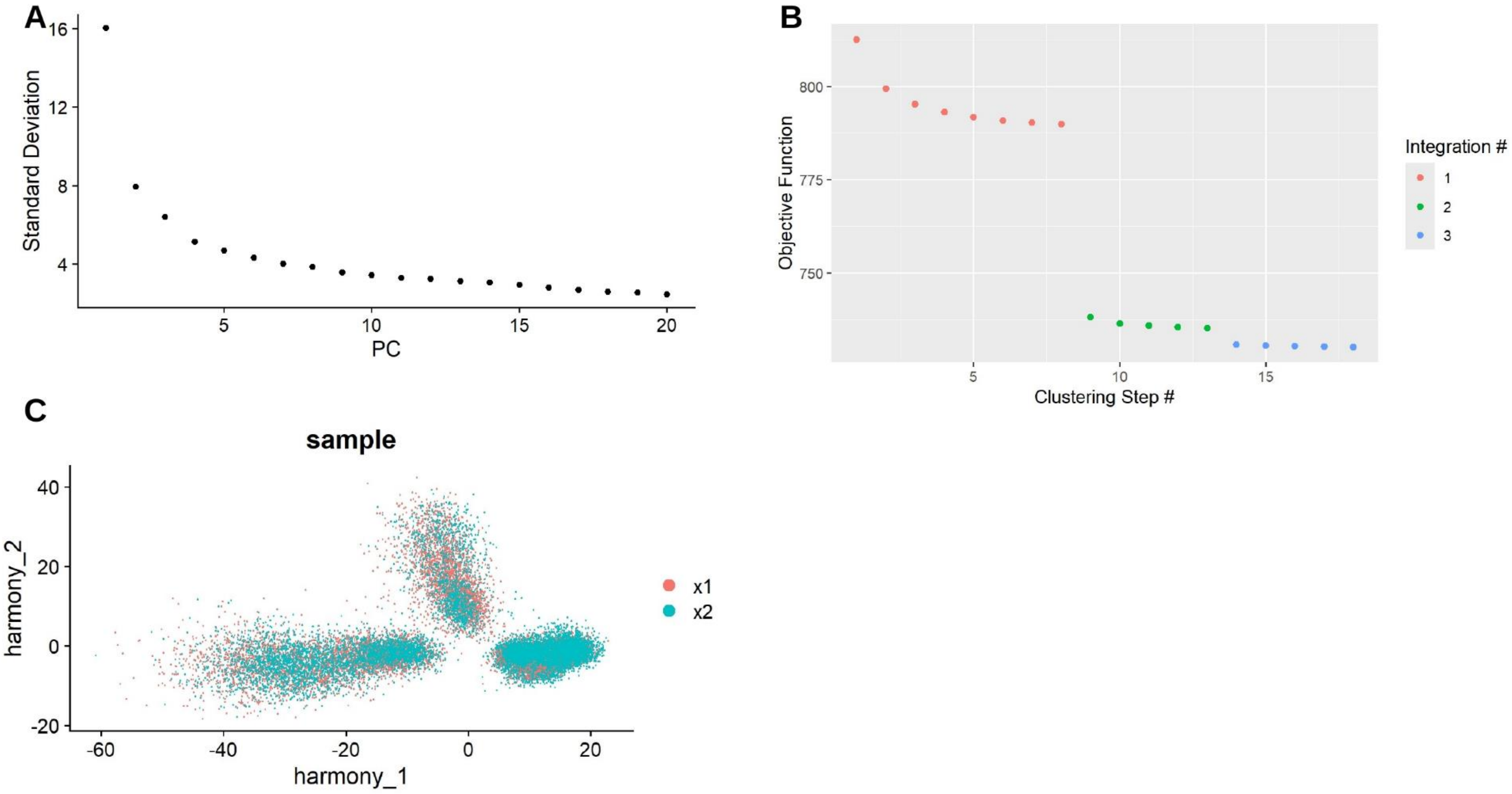


**Supplementary Fig. 3. Principal-component selection and Harmony integration support downstream single-cell analysis.** (A) Elbow plot showing the standard deviation explained by successive principal components (PCs). The first 20 PCs were retained for Harmony integration, UMAP visualization, and graph-based clustering. (B) Harmony objective function plotted across clustering steps for three successive integration rounds. The decrease and subsequent stabilization of the objective function indicate convergence of the integration procedure. (C) Post-integration Harmony embedding colored by donor identity. Substantial mixing of cells from the two donors indicates that Harmony reduced donor-associated separation. Harmony integration used donor identity as the batch variable.

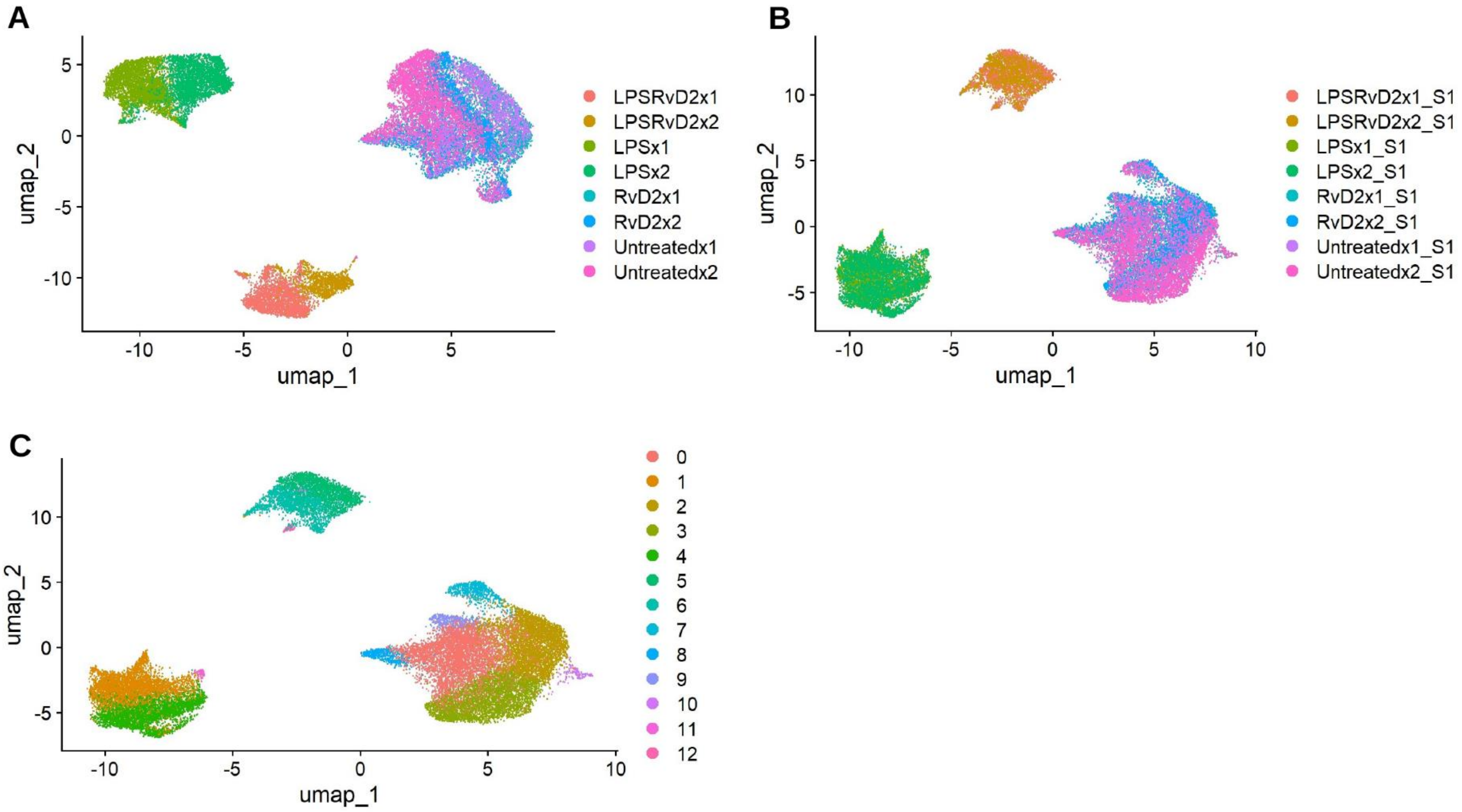



**Supplementary Fig. 4. Harmony integration reduces donor-associated separation while preserving transcriptional structure.** (A) UMAP visualization before Harmony integration, colored by sample, shows separation between cells from the two donors, including cells exposed to the same treatment condition. (B) UMAP visualization after Harmony integration shows increased mixing of cells from the two donors within corresponding treatment-associated regions, indicating reduced donor-associated separation. (C) Post-Harmony UMAP colored by graph-based cluster shows the integrated clustering structure used for downstream monocyte-subset annotation. Harmony integration was performed using donor identity as the batch variable and the first 20 principal components.

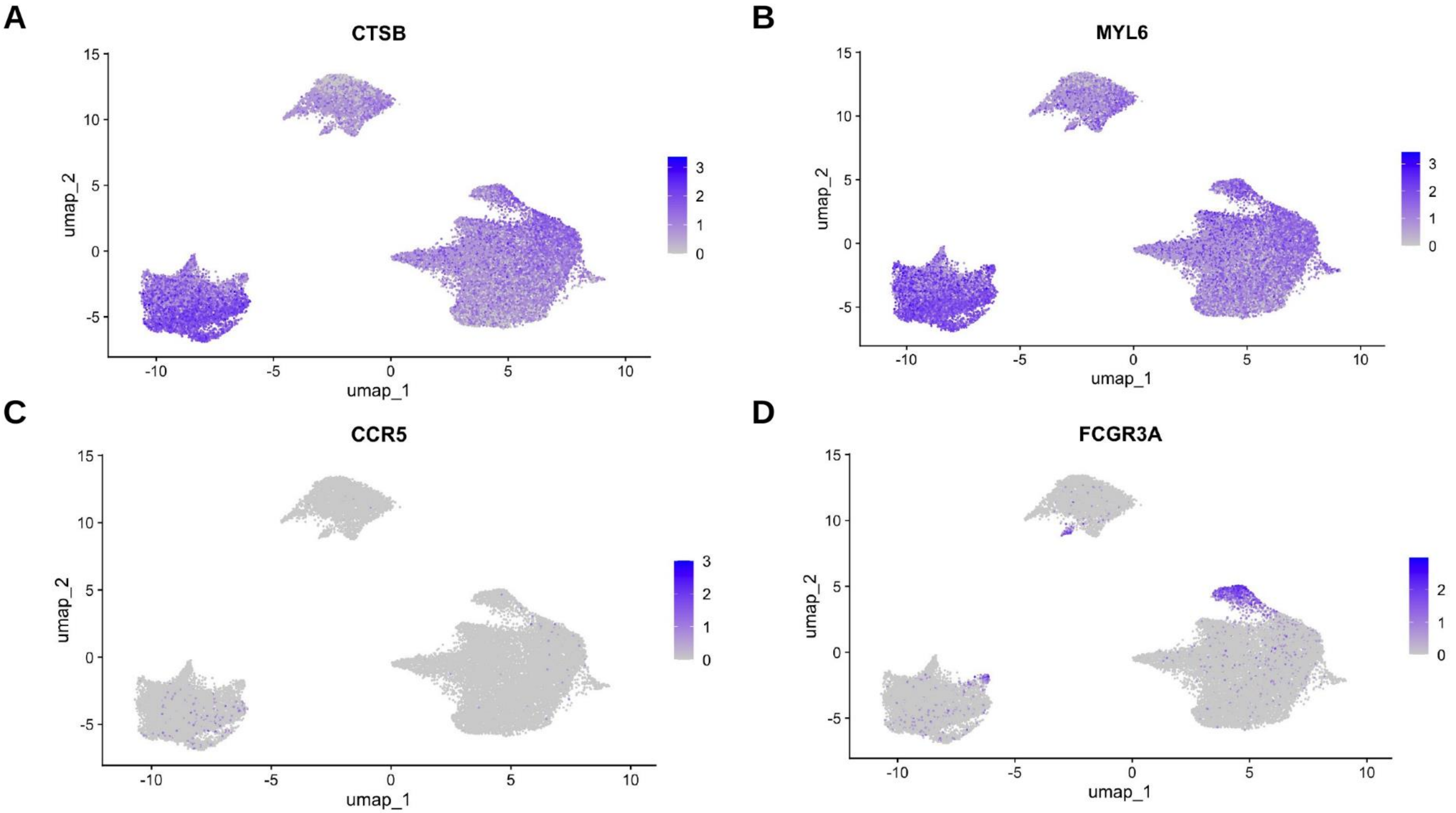


**Supplementary Fig. 5. Coordinated marker expression supports manual annotation of monocyte subsets.** Feature plots show normalized expression across the Harmony-integrated monocyte UMAP. (A, B) *CTSB* and *MYL6* were expressed in overlapping regions subsequently annotated as intermediate monocytes. (C) *CCR5* expression localized to a more restricted population within the *CTSB*- and *MYL6*-expressing region, further supporting its intermediate-monocyte annotation. (D) *FCGR3A* (CD16) expression identified the region assigned to nonclassical monocytes. Subset identities were assigned using coordinated marker-expression patterns rather than any single transcript.

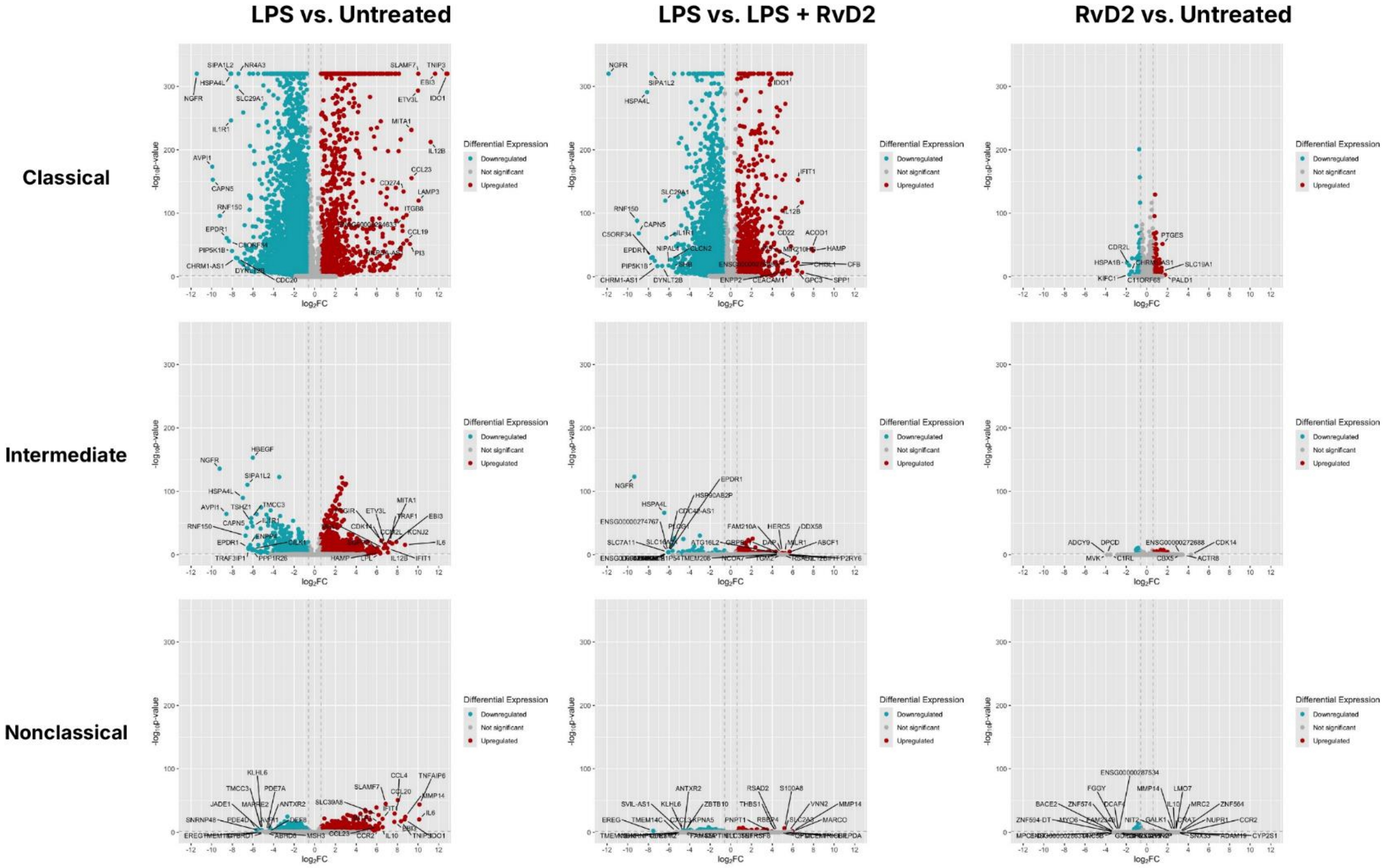


**Supplementary Fig. 6. Volcano plots for each treatment comparison within monocyte subsets.** Differential expression for LPS vs. untreated, LPS vs. LPS + RvD2, and RvD2 vs. untreated (columns) in classical, intermediate, and nonclassical monocytes (rows). Genes higher in the first-named condition are shown in red, genes lower in teal, and nonsignificant genes in grey; dashed lines indicate the fold-change and significance thresholds (|average $log_2$ fold change| > 0.58, a 50% change, and $P < 0.05$). Selected genes are labeled. The LPS vs. untreated comparison in intermediate monocytes is shown in Fig. 3C. Data were obtained from two biologically independent donors.

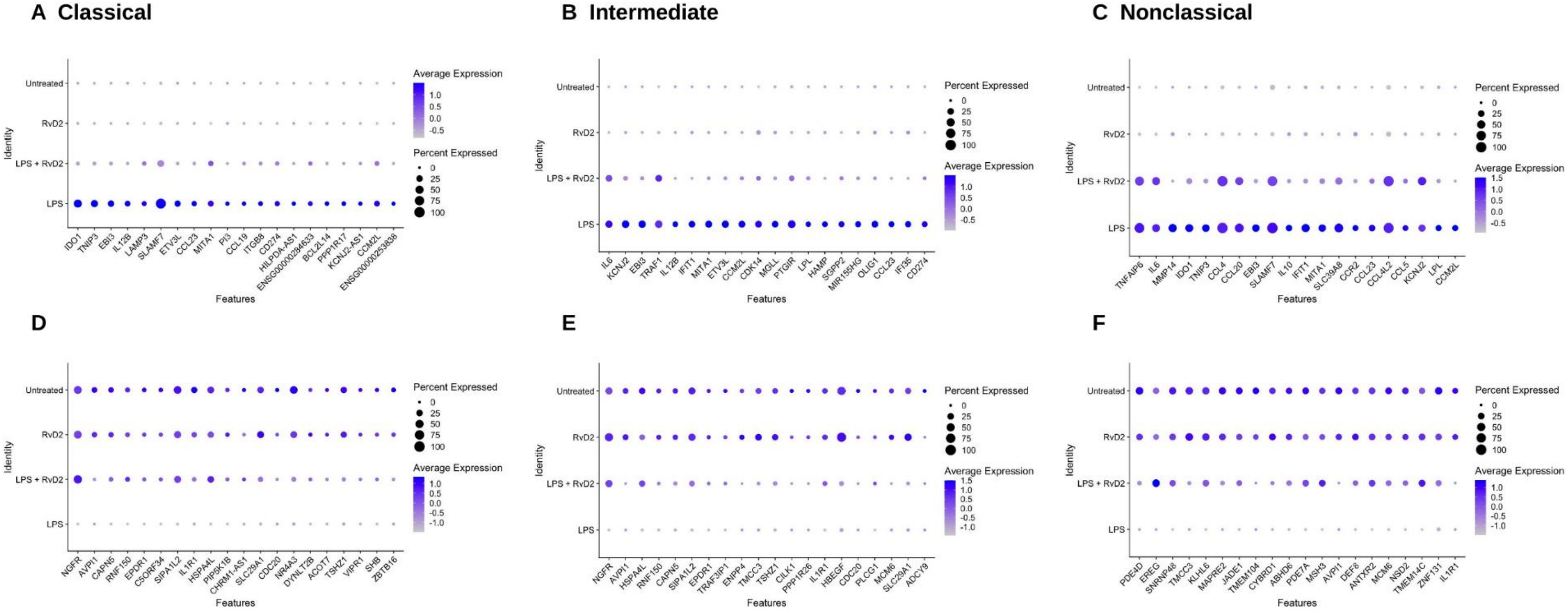


**Supplementary Fig. 7. Subset-specific dot plots of genes higher or lower in LPS-treated monocytes.** Dot plots of the genes selected as significantly higher or lower from the volcano plots of each subset (Supplementary Fig. 6), shown separately for classical (A, D), intermediate (B, E), and nonclassical (C, F) monocytes across the four treatment conditions. Panels A–C show genes higher in LPS-treated cells; panels D–F show genes lower in LPS-treated cells. These genes were pooled across subsets and comparisons, with genes selected more than once shown once, to form the 87-gene set shown in Fig. 3D. Dot size represents the percentage of cells expressing each gene, and color represents scaled average expression. Data were obtained from two biologically independent donors.

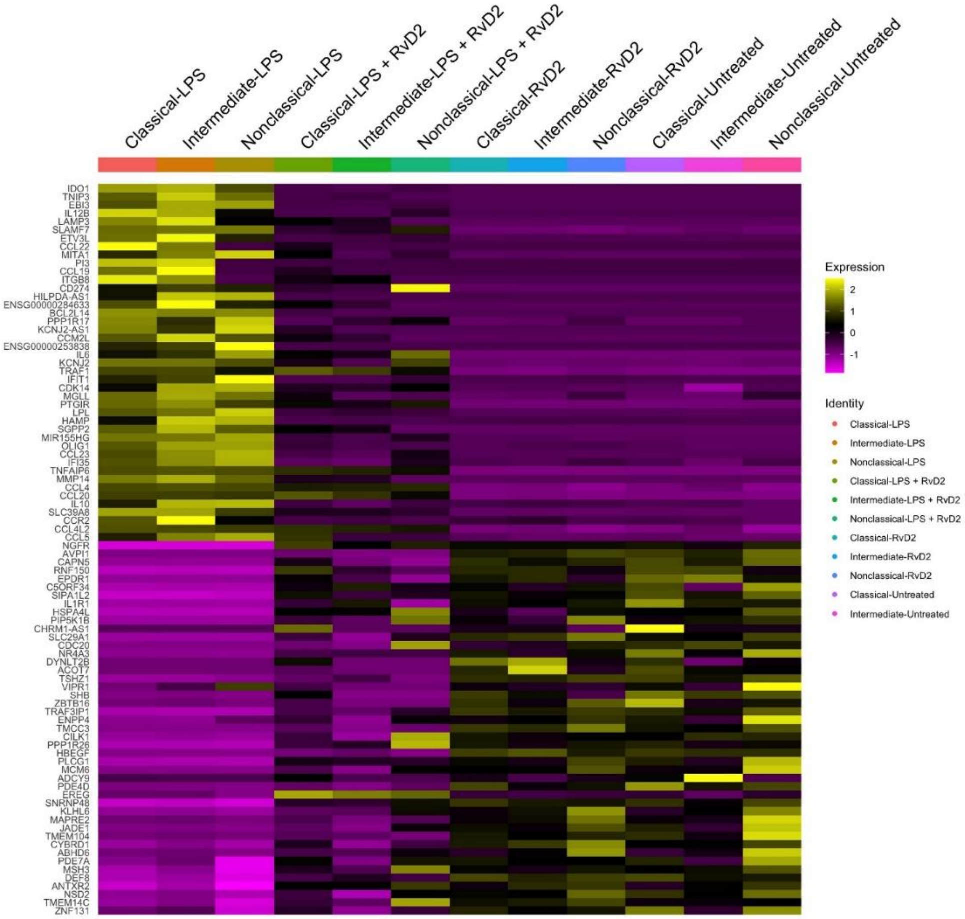


**Supplementary Fig. 8. Heat map of LPS-regulated genes across all treatment-by-subset groups.** Heat map of average expression for the 87 genes shown in Fig. 3D, which were selected from the volcano plots of each subset and pooled across subsets and comparisons, with genes selected more than once shown once. Columns represent the 12 treatment-by-subset groups, rows represent genes, and color indicates scaled average expression. Genes higher in LPS-treated cells are shown in the upper block and genes lower in LPS-treated cells in the lower block. Data were obtained from two biologically independent donors.

### Supplementary Table 1. Gene Ontology biological process enrichment in intermediate monocytes

Gene set enrichment analysis (GSEA) of GO biological process sets, using genes ranked by differential expression within intermediate monocytes. Positive normalized enrichment scores (NES) indicate enrichment toward the first-named condition in each comparison. Only sets with adjusted $P < 0.05$ are listed. Leading-edge size is the number of leading-edge genes of the set. Complete leading-edge gene lists for all sets in part A, and the gene-to-set map for the genes named in the Discussion, are in the accompanying Excel file (Supplementary_Table_1_GSEA_GO.xlsx).

#### 1A. LPS versus untreated: all 486 significant sets (467 higher with LPS, 19 lower with LPS)

| GO ID | GO term | NES | Adjusted P | Direction | Leading-edge size |
|---|---|---|---|---|---|
| GO:0009617 | response to bacterium | 2.40 | 2.91E-8 | Higher with LPS | 110 |
| GO:0019221 | cytokine-mediated signaling pathway | 2.39 | 2.91E-8 | Higher with LPS | 97 |
| GO:0051607 | defense response to virus | 2.28 | 2.91E-8 | Higher with LPS | 70 |
| GO:0009615 | response to virus | 2.27 | 2.91E-8 | Higher with LPS | 87 |
| GO:0006954 | inflammatory response | 2.17 | 2.91E-8 | Higher with LPS | 136 |
| GO:0032103 | positive regulation of response to external stimulus | 2.16 | 2.91E-8 | Higher with LPS | 132 |
| GO:0071345 | cellular response to cytokine stimulus | 2.14 | 2.91E-8 | Higher with LPS | 132 |
| GO:0031349 | positive regulation of defense response | 2.13 | 2.91E-8 | Higher with LPS | 105 |
| GO:0001819 | positive regulation of cytokine production | 2.11 | 2.91E-8 | Higher with LPS | 90 |
| GO:0002250 | adaptive immune response | 2.10 | 2.91E-8 | Higher with LPS | 95 |
| GO:0031347 | regulation of defense response | 2.04 | 2.91E-8 | Higher with LPS | 151 |
| GO:0002694 | regulation of leukocyte activation | 2.04 | 2.91E-8 | Higher with LPS | 98 |
| GO:0002831 | regulation of response to biotic stimulus | 2.03 | 2.91E-8 | Higher with LPS | 113 |
| GO:0002252 | immune effector process | 2.00 | 2.91E-8 | Higher with LPS | 121 |
| GO:0001816 | cytokine production | 2.00 | 2.91E-8 | Higher with LPS | 130 |
| GO:0050865 | regulation of cell activation | 2.00 | 2.91E-8 | Higher with LPS | 103 |
| GO:0001817 | regulation of cytokine production | 2.00 | 2.91E-8 | Higher with LPS | 129 |
| GO:0051249 | regulation of lymphocyte activation | 2.07 | 3.31E-8 | Higher with LPS | 94 |
| GO:0042110 | T cell activation | 2.00 | 3.91E-8 | Higher with LPS | 105 |
| GO:0046651 | lymphocyte proliferation | 2.22 | 4.28E-8 | Higher with LPS | 56 |
| GO:0002237 | response to molecule of bacterial origin | 2.20 | 4.28E-8 | Higher with LPS | 69 |
| GO:0050863 | regulation of T cell activation | 2.14 | 4.28E-8 | Higher with LPS | 73 |
| GO:0042742 | defense response to bacterium | 2.34 | 5.87E-8 | Higher with LPS | 62 |
| GO:0032943 | mononuclear cell proliferation | 2.20 | 8.43E-8 | Higher with LPS | 58 |
| GO:0050670 | regulation of lymphocyte proliferation | 2.29 | 9.54E-8 | Higher with LPS | 48 |
| GO:0032496 | response to lipopolysaccharide | 2.17 | 9.54E-8 | Higher with LPS | 64 |
| GO:0050867 | positive regulation of cell activation | 2.12 | 9.54E-8 | Higher with LPS | 73 |
| GO:0032944 | regulation of mononuclear cell proliferation | 2.28 | 1.25E-7 | Higher with LPS | 48 |

| GO ID | GO term | NES | Adjusted P | Direction | Leading-edge size |
| --- | --- | --- | --- | --- | --- |
| GO:0007159 | leukocyte cell-cell adhesion | 2.07 | 1.44E-7 | Higher with LPS | 83 |
| GO:0002697 | regulation of immune effector process | 2.14 | 1.44E-7 | Higher with LPS | 74 |
| GO:0071219 | cellular response to molecule of bacterial origin | 2.26 | 1.61E-7 | Higher with LPS | 49 |
| GO:0032640 | tumor necrosis factor production | 2.32 | 1.65E-7 | Higher with LPS | 39 |
| GO:0032680 | regulation of tumor necrosis factor production | 2.32 | 1.65E-7 | Higher with LPS | 39 |
| GO:0071706 | tumor necrosis factor superfamily cytokine production | 2.31 | 1.92E-7 | Higher with LPS | 41 |
| GO:1903555 | regulation of tumor necrosis factor superfamily cytokine production | 2.31 | 1.92E-7 | Higher with LPS | 41 |
| GO:0071222 | cellular response to lipopolysaccharide | 2.23 | 2.74E-7 | Higher with LPS | 47 |
| GO:0002696 | positive regulation of leukocyte activation | 2.08 | 3.38E-7 | Higher with LPS | 69 |
| GO:0071674 | mononuclear cell migration | 2.23 | 3.65E-7 | Higher with LPS | 37 |
| GO:0070661 | leukocyte proliferation | 2.11 | 4.42E-7 | Higher with LPS | 61 |
| GO:0070098 | chemokine-mediated signaling pathway | 2.49 | 4.84E-7 | Higher with LPS | 21 |
| GO:0050727 | regulation of inflammatory response | 2.08 | 6.07E-7 | Higher with LPS | 91 |
| GO:1990868 | response to chemokine | 2.47 | 7.28E-7 | Higher with LPS | 23 |
| GO:1990869 | cellular response to chemokine | 2.47 | 7.28E-7 | Higher with LPS | 23 |
| GO:0002822 | regulation of adaptive immune response based on somatic recombination of immune receptors built from immunoglobulin superfamily domains | 2.22 | 7.28E-7 | Higher with LPS | 48 |
| GO:0002833 | positive regulation of response to biotic stimulus | 1.98 | 7.28E-7 | Higher with LPS | 84 |
| GO:0050778 | positive regulation of immune response | 1.81 | 7.28E-7 | Higher with LPS | 129 |
| GO:0002460 | adaptive immune response based on somatic recombination of immune receptors built from immunoglobulin superfamily domains | 2.08 | 8.32E-7 | Higher with LPS | 70 |
| GO:0032760 | positive regulation of tumor necrosis factor production | 2.34 | 9.49E-7 | Higher with LPS | 31 |
| GO:0051251 | positive regulation of lymphocyte activation | 2.05 | 1.10E-6 | Higher with LPS | 63 |
| GO:0045088 | regulation of innate immune response | 1.94 | 1.22E-6 | Higher with LPS | 95 |
| GO:0002685 | regulation of leukocyte migration | 2.17 | 1.23E-6 | Higher with LPS | 54 |
| GO:0046649 | lymphocyte activation | 1.81 | 1.24E-6 | Higher with LPS | 133 |
| GO:0070663 | regulation of leukocyte proliferation | 2.18 | 1.32E-6 | Higher with LPS | 51 |
| GO:0002819 | regulation of adaptive immune response | 2.17 | 1.32E-6 | Higher with LPS | 51 |
| GO:0045071 | negative regulation of viral genome replication | 2.45 | 1.34E-6 | Higher with LPS | 22 |
| GO:0050777 | negative regulation of immune response | 2.20 | 1.36E-6 | Higher with LPS | 51 |
| GO:0046631 | alpha-beta T cell activation | 2.18 | 1.51E-6 | Higher with LPS | 48 |
| GO:0042098 | T cell proliferation | 2.16 | 1.51E-6 | Higher with LPS | 43 |
| GO:0048525 | negative regulation of viral process | 2.40 | 1.59E-6 | Higher with LPS | 26 |
| GO:1903037 | regulation of leukocyte cell-cell adhesion | 2.04 | 1.79E-6 | Higher with LPS | 72 |
| GO:0042129 | regulation of T cell proliferation | 2.23 | 1.97E-6 | Higher with LPS | 30 |

| GO ID | GO term | NES | Adjusted P | Direction | Leading-edge size |
| --- | --- | --- | --- | --- | --- |
| GO:0030595 | leukocyte chemotaxis | 2.22 | 2.02E-6 | Higher with LPS | 34 |
| GO:0045089 | positive regulation of innate immune response | 1.95 | 2.18E-6 | Higher with LPS | 81 |
| GO:0006959 | humoral immune response | 2.32 | 2.25E-6 | Higher with LPS | 26 |
| GO:0071216 | cellular response to biotic stimulus | 2.10 | 3.51E-6 | Higher with LPS | 44 |
| GO:0030217 | T cell differentiation | 2.03 | 3.57E-6 | Higher with LPS | 67 |
| GO:0050900 | leukocyte migration | 2.03 | 3.62E-6 | Higher with LPS | 70 |
| GO:0022409 | positive regulation of cell-cell adhesion | 2.05 | 4.15E-6 | Higher with LPS | 57 |
| GO:1903557 | positive regulation of tumor necrosis factor superfamily cytokine production | 2.27 | 4.50E-6 | Higher with LPS | 32 |
| GO:0002688 | regulation of leukocyte chemotaxis | 2.28 | 5.46E-6 | Higher with LPS | 32 |
| GO:0097529 | myeloid leukocyte migration | 2.14 | 5.92E-6 | Higher with LPS | 35 |
| GO:0002366 | leukocyte activation involved in immune response | 1.99 | 7.02E-6 | Higher with LPS | 67 |
| GO:0002521 | leukocyte differentiation | 1.78 | 7.26E-6 | Higher with LPS | 99 |
| GO:0050729 | positive regulation of inflammatory response | 2.23 | 7.59E-6 | Higher with LPS | 36 |
| GO:0002698 | negative regulation of immune effector process | 2.31 | 8.73E-6 | Higher with LPS | 30 |
| GO:1903900 | regulation of viral life cycle | 2.21 | 1.13E-5 | Higher with LPS | 29 |
| GO:0050671 | positive regulation of lymphocyte proliferation | 2.21 | 1.16E-5 | Higher with LPS | 26 |
| GO:1903039 | positive regulation of leukocyte cell-cell adhesion | 2.02 | 1.22E-5 | Higher with LPS | 53 |
| GO:0002263 | cell activation involved in immune response | 1.98 | 1.22E-5 | Higher with LPS | 67 |
| GO:0060326 | cell chemotaxis | 2.05 | 1.29E-5 | Higher with LPS | 39 |
| GO:0002690 | positive regulation of leukocyte chemotaxis | 2.27 | 1.33E-5 | Higher with LPS | 18 |
| GO:0050920 | regulation of chemotaxis | 2.15 | 1.33E-5 | Higher with LPS | 25 |
| GO:0050870 | positive regulation of T cell activation | 2.06 | 1.33E-5 | Higher with LPS | 48 |
| GO:0006935 | chemotaxis | 1.98 | 1.45E-5 | Higher with LPS | 47 |
| GO:0042330 | taxis | 1.98 | 1.45E-5 | Higher with LPS | 47 |
| GO:0032946 | positive regulation of mononuclear cell proliferation | 2.20 | 1.49E-5 | Higher with LPS | 26 |
| GO:0002687 | positive regulation of leukocyte migration | 2.17 | 1.49E-5 | Higher with LPS | 29 |
| GO:0050792 | regulation of viral process | 2.15 | 2.15E-5 | Higher with LPS | 34 |
| GO:0022407 | regulation of cell-cell adhesion | 1.82 | 2.50E-5 | Higher with LPS | 71 |
| GO:0002548 | monocyte chemotaxis | 2.33 | 2.86E-5 | Higher with LPS | 10 |
| GO:1903131 | mononuclear cell differentiation | 1.79 | 2.86E-5 | Higher with LPS | 83 |
| GO:0002704 | negative regulation of leukocyte mediated immunity | 2.30 | 3.12E-5 | Higher with LPS | 20 |
| GO:0019730 | antimicrobial humoral response | 2.30 | 3.95E-5 | Higher with LPS | 16 |
| GO:0002703 | regulation of leukocyte mediated immunity | 1.98 | 4.09E-5 | Higher with LPS | 45 |
| GO:0002456 | T cell mediated immunity | 2.18 | 4.14E-5 | Higher with LPS | 32 |
| GO:0001906 | cell killing | 2.11 | 4.14E-5 | Higher with LPS | 50 |

| GO ID | GO term | NES | Adjusted P | Direction | Leading-edge size |
| --- | --- | --- | --- | --- | --- |
| GO:0045785 | positive regulation of cell adhesion | 1.86 | 4.14E-5 | Higher with LPS | 69 |
| GO:0097696 | cell surface receptor signaling pathway via STAT | 2.15 | 4.19E-5 | Higher with LPS | 20 |
| GO:0046632 | alpha-beta T cell differentiation | 2.12 | 4.19E-5 | Higher with LPS | 37 |
| GO:1902105 | regulation of leukocyte differentiation | 1.94 | 4.96E-5 | Higher with LPS | 56 |
| GO:0046634 | regulation of alpha-beta T cell activation | 2.13 | 5.45E-5 | Higher with LPS | 33 |
| GO:0002820 | negative regulation of adaptive immune response | 2.26 | 5.51E-5 | Higher with LPS | 18 |
| GO:0002683 | negative regulation of immune system process | 1.83 | 5.61E-5 | Higher with LPS | 81 |
| GO:0050921 | positive regulation of chemotaxis | 2.17 | 5.66E-5 | Higher with LPS | 21 |
| GO:0045069 | regulation of viral genome replication | 2.24 | 5.90E-5 | Higher with LPS | 27 |
| GO:0043367 | CD4-positive, alpha-beta T cell differentiation | 2.11 | 8.68E-5 | Higher with LPS | 31 |
| GO:0045619 | regulation of lymphocyte differentiation | 2.00 | 8.77E-5 | Higher with LPS | 42 |
| GO:0032722 | positive regulation of chemokine production | 2.25 | 9.55E-5 | Higher with LPS | 19 |
| GO:0070665 | positive regulation of leukocyte proliferation | 2.08 | 9.55E-5 | Higher with LPS | 26 |
| GO:0002709 | regulation of T cell mediated immunity | 2.16 | 9.96E-5 | Higher with LPS | 24 |
| GO:0032602 | chemokine production | 2.17 | 1.04E-4 | Higher with LPS | 21 |
| GO:0032642 | regulation of chemokine production | 2.17 | 1.04E-4 | Higher with LPS | 21 |
| GO:0002443 | leukocyte mediated immunity | 1.84 | 1.23E-4 | Higher with LPS | 73 |
| GO:0007259 | cell surface receptor signaling pathway via JAK-STAT | 2.10 | 1.34E-4 | Higher with LPS | 19 |
| GO:0030098 | lymphocyte differentiation | 1.79 | 1.35E-4 | Higher with LPS | 69 |
| GO:0098609 | cell-cell adhesion | 1.68 | 1.35E-4 | Higher with LPS | 90 |
| GO:0045580 | regulation of T cell differentiation | 1.98 | 1.36E-4 | Higher with LPS | 36 |
| GO:0061844 | antimicrobial humoral immune response mediated by antimicrobial peptide | 2.23 | 1.42E-4 | Higher with LPS | 14 |
| GO:0002526 | acute inflammatory response | 2.20 | 1.42E-4 | Higher with LPS | 19 |
| GO:0002286 | T cell activation involved in immune response | 2.08 | 1.42E-4 | Higher with LPS | 36 |
| GO:0002764 | immune response-regulating signaling pathway | 1.70 | 1.42E-4 | Higher with LPS | 130 |
| GO:0098586 | cellular response to virus | 2.21 | 1.44E-4 | Higher with LPS | 17 |
| GO:0071396 | cellular response to lipid | 1.73 | 1.45E-4 | Higher with LPS | 67 |
| GO:0042102 | positive regulation of T cell proliferation | 2.15 | 1.49E-4 | Higher with LPS | 18 |
| GO:0002706 | regulation of lymphocyte mediated immunity | 2.00 | 1.52E-4 | Higher with LPS | 35 |
| GO:0002292 | T cell differentiation involved in immune response | 2.17 | 1.54E-4 | Higher with LPS | 31 |
| GO:0035710 | CD4-positive, alpha-beta T cell activation | 2.07 | 1.72E-4 | Higher with LPS | 34 |
| GO:0033993 | response to lipid | 1.62 | 1.74E-4 | Higher with LPS | 102 |
| GO:0042093 | T-helper cell differentiation | 2.12 | 1.77E-4 | Higher with LPS | 27 |
| GO:0002221 | pattern recognition receptor signaling pathway | 1.87 | 1.79E-4 | Higher with LPS | 64 |
| GO:0002274 | myeloid leukocyte activation | 1.93 | 1.81E-4 | Higher with LPS | 59 |

| GO ID | GO term | NES | Adjusted P | Direction | Leading-edge size |
| --- | --- | --- | --- | --- | --- |
| GO:0002758 | innate immune response-activating signaling pathway | 1.83 | 1.92E-4 | Higher with LPS | 65 |
| GO:1901623 | regulation of lymphocyte chemotaxis | 2.21 | 2.05E-4 | Higher with LPS | 9 |
| GO:0032635 | interleukin-6 production | 2.04 | 2.06E-4 | Higher with LPS | 28 |
| GO:0032675 | regulation of interleukin-6 production | 2.04 | 2.06E-4 | Higher with LPS | 28 |
| GO:0002710 | negative regulation of T cell mediated immunity | 2.18 | 2.22E-4 | Higher with LPS | 11 |
| GO:2000107 | negative regulation of leukocyte apoptotic process | 2.17 | 2.45E-4 | Higher with LPS | 13 |
| GO:0045621 | positive regulation of lymphocyte differentiation | 2.03 | 2.54E-4 | Higher with LPS | 30 |
| GO:0042116 | macrophage activation | 2.06 | 2.67E-4 | Higher with LPS | 27 |
| GO:0030155 | regulation of cell adhesion | 1.62 | 2.73E-4 | Higher with LPS | 105 |
| GO:0071675 | regulation of mononuclear cell migration | 2.05 | 2.73E-4 | Higher with LPS | 36 |
| GO:0002823 | negative regulation of adaptive immune response based on somatic recombination of immune receptors built from immunoglobulin superfamily domains | 2.21 | 2.85E-4 | Higher with LPS | 16 |
| GO:0034340 | response to type I interferon | 2.10 | 3.01E-4 | Higher with LPS | 22 |
| GO:0002544 | chronic inflammatory response | 2.15 | 3.02E-4 | Higher with LPS | 11 |
| GO:0072540 | T-helper 17 cell lineage commitment | 2.19 | 3.03E-4 | Higher with LPS | 6 |
| GO:0002287 | alpha-beta T cell activation involved in immune response | 2.15 | 3.07E-4 | Higher with LPS | 28 |
| GO:0002293 | alpha-beta T cell differentiation involved in immune response | 2.15 | 3.07E-4 | Higher with LPS | 28 |
| GO:0002294 | CD4-positive, alpha-beta T cell differentiation involved in immune response | 2.15 | 3.07E-4 | Higher with LPS | 28 |
| GO:0032693 | negative regulation of interleukin-10 production | 2.16 | 3.15E-4 | Higher with LPS | 7 |
| GO:0002218 | activation of innate immune response | 1.80 | 3.15E-4 | Higher with LPS | 68 |
| GO:0051046 | regulation of secretion | 1.78 | 3.21E-4 | Higher with LPS | 63 |
| GO:0000226 | microtubule cytoskeleton organization | -1.64 | 3.52E-4 | Lower with LPS | 95 |
| GO:0001818 | negative regulation of cytokine production | 1.86 | 3.65E-4 | Higher with LPS | 45 |
| GO:0002699 | positive regulation of immune effector process | 1.88 | 4.06E-4 | Higher with LPS | 48 |
| GO:0002449 | lymphocyte mediated immunity | 1.86 | 4.19E-4 | Higher with LPS | 51 |
| GO:0016032 | viral process | 1.70 | 4.77E-4 | Higher with LPS | 64 |
| GO:0071677 | positive regulation of mononuclear cell migration | 2.08 | 5.30E-4 | Higher with LPS | 21 |
| GO:0002295 | T-helper cell lineage commitment | 2.17 | 5.34E-4 | Higher with LPS | 7 |
| GO:0032611 | interleukin-1 beta production | 2.08 | 5.34E-4 | Higher with LPS | 24 |
| GO:0032651 | regulation of interleukin-1 beta production | 2.08 | 5.34E-4 | Higher with LPS | 24 |
| GO:0042088 | T-helper 1 type immune response | 2.13 | 5.52E-4 | Higher with LPS | 16 |
| GO:1903706 | regulation of hemopoiesis | 1.75 | 5.52E-4 | Higher with LPS | 62 |
| GO:0032755 | positive regulation of interleukin-6 production | 2.09 | 5.85E-4 | Higher with LPS | 23 |
| GO:0002360 | T cell lineage commitment | 2.14 | 6.08E-4 | Higher with LPS | 9 |
| GO:0008285 | negative regulation of cell population proliferation | 1.62 | 6.17E-4 | Higher with LPS | 79 |

| GO ID | GO term | NES | Adjusted P | Direction | Leading-edge size |
| --- | --- | --- | --- | --- | --- |
| GO:0002285 | lymphocyte activation involved in immune response | 1.89 | 6.24E-4 | Higher with LPS | 49 |
| GO:0046903 | secretion | 1.62 | 6.28E-4 | Higher with LPS | 91 |
| GO:0140888 | interferon-mediated signaling pathway | 2.05 | 6.57E-4 | Higher with LPS | 33 |
| GO:2000514 | regulation of CD4-positive, alpha-beta T cell activation | 2.04 | 6.61E-4 | Higher with LPS | 15 |
| GO:1905954 | positive regulation of lipid localization | 2.06 | 6.94E-4 | Higher with LPS | 24 |
| GO:0030001 | metal ion transport | 1.66 | 7.03E-4 | Higher with LPS | 65 |
| GO:0045625 | regulation of T-helper 1 cell differentiation | 2.09 | 7.03E-4 | Higher with LPS | 6 |
| GO:0002363 | alpha-beta T cell lineage commitment | 2.11 | 7.04E-4 | Higher with LPS | 8 |
| GO:0046637 | regulation of alpha-beta T cell differentiation | 2.03 | 7.04E-4 | Higher with LPS | 24 |
| GO:0019079 | viral genome replication | 1.96 | 7.24E-4 | Higher with LPS | 23 |
| GO:0002707 | negative regulation of lymphocyte mediated immunity | 2.12 | 7.28E-4 | Higher with LPS | 16 |
| GO:0043370 | regulation of CD4-positive, alpha-beta T cell differentiation | 2.11 | 7.96E-4 | Higher with LPS | 15 |
| GO:0032613 | interleukin-10 production | 2.11 | 8.71E-4 | Higher with LPS | 14 |
| GO:0032653 | regulation of interleukin-10 production | 2.11 | 8.71E-4 | Higher with LPS | 14 |
| GO:0045582 | positive regulation of T cell differentiation | 1.94 | 9.17E-4 | Higher with LPS | 26 |
| GO:0051091 | positive regulation of DNA-binding transcription factor activity | 1.89 | 9.48E-4 | Higher with LPS | 33 |
| GO:0051241 | negative regulation of multicellular organismal process | 1.55 | 9.68E-4 | Higher with LPS | 118 |
| GO:0045622 | regulation of T-helper cell differentiation | 2.12 | 0.0010 | Higher with LPS | 13 |
| GO:0034612 | response to tumor necrosis factor | 1.79 | 0.0010 | Higher with LPS | 53 |
| GO:0043270 | positive regulation of monoatomic ion transport | 1.99 | 0.0010 | Higher with LPS | 24 |
| GO:0010876 | lipid localization | 1.76 | 0.0010 | Higher with LPS | 37 |
| GO:0031109 | microtubule polymerization or depolymerization | -2.01 | 0.0010 | Lower with LPS | 40 |
| GO:1905952 | regulation of lipid localization | 1.98 | 0.0011 | Higher with LPS | 23 |
| GO:0007017 | microtubule-based process | -1.55 | 0.0011 | Lower with LPS | 126 |
| GO:0050691 | regulation of defense response to virus by host | 2.09 | 0.0011 | Higher with LPS | 15 |
| GO:0040017 | positive regulation of locomotion | 1.65 | 0.0011 | Higher with LPS | 85 |
| GO:0071357 | cellular response to type I interferon | 2.04 | 0.0011 | Higher with LPS | 20 |
| GO:0001914 | regulation of T cell mediated cytotoxicity | 2.08 | 0.0012 | Higher with LPS | 16 |
| GO:1901224 | positive regulation of non-canonical NF-kappaB signal transduction | 2.06 | 0.0012 | Higher with LPS | 18 |
| GO:0006953 | acute-phase response | 2.13 | 0.0012 | Higher with LPS | 9 |
| GO:0043369 | CD4-positive or CD8-positive, alpha-beta T cell lineage commitment | 2.07 | 0.0012 | Higher with LPS | 8 |
| GO:1903530 | regulation of secretion by cell | 1.72 | 0.0012 | Higher with LPS | 50 |
| GO:0071356 | cellular response to tumor necrosis factor | 1.85 | 0.0013 | Higher with LPS | 50 |
| GO:0050868 | negative regulation of T cell activation | 1.95 | 0.0013 | Higher with LPS | 27 |
| GO:0032612 | interleukin-1 production | 2.00 | 0.0014 | Higher with LPS | 25 |

| GO ID | GO term | NES | Adjusted P | Direction | Leading-edge size |
|---|---|---|---|---|---|
| GO:0032652 | regulation of interleukin-1 production | 2.00 | 0.0014 | Higher with LPS | 25 |
| GO:0002695 | negative regulation of leukocyte activation | 1.87 | 0.0014 | Higher with LPS | 36 |
| GO:0019058 | viral life cycle | 1.74 | 0.0014 | Higher with LPS | 52 |
| GO:0002673 | regulation of acute inflammatory response | 2.06 | 0.0016 | Higher with LPS | 8 |
| GO:0002825 | regulation of T-helper 1 type immune response | 2.06 | 0.0016 | Higher with LPS | 13 |
| GO:0032615 | interleukin-12 production | 2.00 | 0.0016 | Higher with LPS | 18 |
| GO:0032655 | regulation of interleukin-12 production | 2.00 | 0.0016 | Higher with LPS | 18 |
| GO:0032892 | positive regulation of organic acid transport | 2.07 | 0.0016 | Higher with LPS | 12 |
| GO:0002753 | cytoplasmic pattern recognition receptor signaling pathway | 1.76 | 0.0017 | Higher with LPS | 42 |
| GO:0030335 | positive regulation of cell migration | 1.66 | 0.0019 | Higher with LPS | 83 |
| GO:0051048 | negative regulation of secretion | 1.92 | 0.0019 | Higher with LPS | 22 |
| GO:0002757 | immune response-activating signaling pathway | 1.60 | 0.0019 | Higher with LPS | 116 |
| GO:0140353 | lipid export from cell | 2.06 | 0.0019 | Higher with LPS | 11 |
| GO:0050864 | regulation of B cell activation | 1.89 | 0.0019 | Higher with LPS | 27 |
| GO:0043123 | positive regulation of canonical NF-kappaB signal transduction | 1.76 | 0.0019 | Higher with LPS | 45 |
| GO:0001913 | T cell mediated cytotoxicity | 2.05 | 0.0022 | Higher with LPS | 18 |
| GO:0048247 | lymphocyte chemotaxis | 2.03 | 0.0023 | Higher with LPS | 9 |
| GO:0034341 | response to type II interferon | 1.89 | 0.0023 | Higher with LPS | 40 |
| GO:0043373 | CD4-positive, alpha-beta T cell lineage commitment | 2.05 | 0.0023 | Higher with LPS | 7 |
| GO:2000147 | positive regulation of cell motility | 1.65 | 0.0023 | Higher with LPS | 84 |
| GO:0140352 | export from cell | 1.55 | 0.0024 | Higher with LPS | 81 |
| GO:0072539 | T-helper 17 cell differentiation | 2.04 | 0.0024 | Higher with LPS | 11 |
| GO:0140131 | positive regulation of lymphocyte chemotaxis | 2.04 | 0.0027 | Higher with LPS | 6 |
| GO:0090026 | positive regulation of monocyte chemotaxis | 2.05 | 0.0027 | Higher with LPS | 5 |
| GO:1902107 | positive regulation of leukocyte differentiation | 1.80 | 0.0028 | Higher with LPS | 32 |
| GO:1903708 | positive regulation of hemopoiesis | 1.80 | 0.0028 | Higher with LPS | 32 |
| GO:1903038 | negative regulation of leukocyte cell-cell adhesion | 1.91 | 0.0029 | Higher with LPS | 27 |
| GO:0045453 | bone resorption | 2.05 | 0.0029 | Higher with LPS | 20 |
| GO:0043122 | regulation of canonical NF-kappaB signal transduction | 1.70 | 0.0031 | Higher with LPS | 48 |
| GO:0032940 | secretion by cell | 1.57 | 0.0032 | Higher with LPS | 79 |
| GO:0071887 | leukocyte apoptotic process | 1.88 | 0.0032 | Higher with LPS | 20 |
| GO:0051050 | positive regulation of transport | 1.55 | 0.0032 | Higher with LPS | 121 |
| GO:0002230 | positive regulation of defense response to virus by host | 2.02 | 0.0033 | Higher with LPS | 13 |
| GO:0033033 | negative regulation of myeloid cell apoptotic process | 2.01 | 0.0033 | Higher with LPS | 6 |
| GO:2000193 | positive regulation of fatty acid transport | 2.04 | 0.0035 | Higher with LPS | 10 |

| GO ID | GO term | NES | Adjusted P | Direction | Leading-edge size |
| --- | --- | --- | --- | --- | --- |
| GO:0051250 | negative regulation of lymphocyte activation | 1.86 | 0.0036 | Higher with LPS | 34 |
| GO:0050866 | negative regulation of cell activation | 1.79 | 0.0036 | Higher with LPS | 37 |
| GO:0060759 | regulation of response to cytokine stimulus | 1.79 | 0.0036 | Higher with LPS | 28 |
| GO:2000401 | regulation of lymphocyte migration | 1.97 | 0.0036 | Higher with LPS | 14 |
| GO:0007249 | canonical NF-kappaB signal transduction | 1.64 | 0.0036 | Higher with LPS | 59 |
| GO:0060284 | regulation of cell development | 1.53 | 0.0037 | Higher with LPS | 84 |
| GO:0070664 | negative regulation of leukocyte proliferation | 1.96 | 0.0040 | Higher with LPS | 21 |
| GO:0001959 | regulation of cytokine-mediated signaling pathway | 1.80 | 0.0042 | Higher with LPS | 24 |
| GO:0002253 | activation of immune response | 1.54 | 0.0042 | Higher with LPS | 98 |
| GO:0045765 | regulation of angiogenesis | 1.70 | 0.0044 | Higher with LPS | 39 |
| GO:0072538 | T-helper 17 type immune response | 2.01 | 0.0045 | Higher with LPS | 13 |
| GO:0071346 | cellular response to type II interferon | 1.86 | 0.0045 | Higher with LPS | 32 |
| GO:0007186 | G protein-coupled receptor signaling pathway | 1.67 | 0.0045 | Higher with LPS | 65 |
| GO:0051092 | positive regulation of NF-kappaB transcription factor activity | 1.85 | 0.0045 | Higher with LPS | 24 |
| GO:0001889 | liver development | 1.86 | 0.0046 | Higher with LPS | 19 |
| GO:0061008 | hepaticobiliary system development | 1.86 | 0.0046 | Higher with LPS | 19 |
| GO:0034103 | regulation of tissue remodeling | 1.96 | 0.0047 | Higher with LPS | 16 |
| GO:0032731 | positive regulation of interleukin-1 beta production | 1.97 | 0.0049 | Higher with LPS | 16 |
| GO:1905517 | macrophage migration | 2.01 | 0.0051 | Higher with LPS | 13 |
| GO:0061756 | leukocyte adhesion to vascular endothelial cell | 1.97 | 0.0051 | Higher with LPS | 12 |
| GO:0042092 | type 2 immune response | 1.99 | 0.0052 | Higher with LPS | 10 |
| GO:0010818 | T cell chemotaxis | 2.01 | 0.0053 | Higher with LPS | 6 |
| GO:0007204 | positive regulation of cytosolic calcium ion concentration | 1.93 | 0.0054 | Higher with LPS | 23 |
| GO:0019722 | calcium-mediated signaling | 1.78 | 0.0056 | Higher with LPS | 29 |
| GO:0098771 | inorganic ion homeostasis | 1.59 | 0.0057 | Higher with LPS | 42 |
| GO:0060337 | type I interferon-mediated signaling pathway | 1.93 | 0.0057 | Higher with LPS | 19 |
| GO:0048771 | tissue remodeling | 1.82 | 0.0057 | Higher with LPS | 33 |
| GO:0031341 | regulation of cell killing | 1.87 | 0.0057 | Higher with LPS | 20 |
| GO:0050829 | defense response to Gram-negative bacterium | 1.98 | 0.0060 | Higher with LPS | 12 |
| GO:2000106 | regulation of leukocyte apoptotic process | 1.93 | 0.0061 | Higher with LPS | 18 |
| GO:0002828 | regulation of type 2 immune response | 1.97 | 0.0065 | Higher with LPS | 8 |
| GO:0097530 | granulocyte migration | 1.84 | 0.0066 | Higher with LPS | 24 |
| GO:0046635 | positive regulation of alpha-beta T cell activation | 1.90 | 0.0068 | Higher with LPS | 18 |
| GO:0009306 | protein secretion | 1.70 | 0.0069 | Higher with LPS | 35 |
| GO:0035592 | establishment of protein localization to extracellular region | 1.70 | 0.0069 | Higher with LPS | 35 |

| GO ID | GO term | NES | Adjusted P | Direction | Leading-edge size |
| --- | --- | --- | --- | --- | --- |
| GO:0001909 | leukocyte mediated cytotoxicity | 1.85 | 0.0070 | Higher with LPS | 35 |
| GO:0050830 | defense response to Gram-positive bacterium | 1.90 | 0.0073 | Higher with LPS | 21 |
| GO:0032945 | negative regulation of mononuclear cell proliferation | 1.88 | 0.0073 | Higher with LPS | 19 |
| GO:0045063 | T-helper 1 cell differentiation | 2.01 | 0.0074 | Higher with LPS | 12 |
| GO:0002752 | cell surface pattern recognition receptor signaling pathway | 1.90 | 0.0083 | Higher with LPS | 27 |
| GO:0046640 | regulation of alpha-beta T cell proliferation | 1.97 | 0.0083 | Higher with LPS | 13 |
| GO:0097028 | dendritic cell differentiation | 1.97 | 0.0087 | Higher with LPS | 13 |
| GO:0090025 | regulation of monocyte chemotaxis | 2.01 | 0.0087 | Higher with LPS | 5 |
| GO:0001910 | regulation of leukocyte mediated cytotoxicity | 1.89 | 0.0089 | Higher with LPS | 19 |
| GO:0010721 | negative regulation of cell development | 1.68 | 0.0089 | Higher with LPS | 35 |
| GO:0055090 | acylglycerol homeostasis | 1.96 | 0.0090 | Higher with LPS | 5 |
| GO:0070328 | triglyceride homeostasis | 1.96 | 0.0090 | Higher with LPS | 5 |
| GO:0002220 | innate immune response activating cell surface receptor signaling pathway | 1.88 | 0.0090 | Higher with LPS | 24 |
| GO:0001916 | positive regulation of T cell mediated cytotoxicity | 1.93 | 0.0092 | Higher with LPS | 13 |
| GO:1901222 | regulation of non-canonical NF-kappaB signal transduction | 1.84 | 0.0095 | Higher with LPS | 20 |
| GO:0046633 | alpha-beta T cell proliferation | 1.90 | 0.0096 | Higher with LPS | 13 |
| GO:0002824 | positive regulation of adaptive immune response based on somatic recombination of immune receptors built from immunoglobulin superfamily domains | 1.77 | 0.0098 | Higher with LPS | 28 |
| GO:0050688 | regulation of defense response to virus | 1.89 | 0.0100 | Higher with LPS | 17 |
| GO:2000403 | positive regulation of lymphocyte migration | 1.95 | 0.0101 | Higher with LPS | 11 |
| GO:0007019 | microtubule depolymerization | -1.93 | 0.0101 | Lower with LPS | 13 |
| GO:0050708 | regulation of protein secretion | 1.74 | 0.0101 | Higher with LPS | 27 |
| GO:0042100 | B cell proliferation | 1.83 | 0.0101 | Higher with LPS | 15 |
| GO:0071692 | protein localization to extracellular region | 1.69 | 0.0102 | Higher with LPS | 35 |
| GO:0071715 | icosanoid transport | 1.99 | 0.0102 | Higher with LPS | 10 |
| GO:0032303 | regulation of icosanoid secretion | 1.92 | 0.0103 | Higher with LPS | 8 |
| GO:1901342 | regulation of vasculature development | 1.68 | 0.0104 | Higher with LPS | 39 |
| GO:0032890 | regulation of organic acid transport | 1.88 | 0.0105 | Higher with LPS | 15 |
| GO:0001894 | tissue homeostasis | 1.75 | 0.0105 | Higher with LPS | 36 |
| GO:0060249 | anatomical structure homeostasis | 1.75 | 0.0105 | Higher with LPS | 36 |
| GO:0032102 | negative regulation of response to external stimulus | 1.58 | 0.0105 | Higher with LPS | 50 |
| GO:0015908 | fatty acid transport | 1.88 | 0.0105 | Higher with LPS | 16 |
| GO:0031110 | regulation of microtubule polymerization or depolymerization | -1.88 | 0.0105 | Lower with LPS | 26 |
| GO:0080164 | regulation of nitric oxide metabolic process | 1.86 | 0.0105 | Higher with LPS | 14 |
| GO:0001562 | response to protozoan | 1.98 | 0.0106 | Higher with LPS | 12 |

| GO ID | GO term | NES | Adjusted P | Direction | Leading-edge size |
|---|---|---|---|---|---|
| GO:0051090 | regulation of DNA-binding transcription factor activity | 1.61 | 0.0109 | Higher with LPS | 44 |
| GO:0015732 | prostaglandin transport | 1.95 | 0.0113 | Higher with LPS | 9 |
| GO:0032757 | positive regulation of interleukin-8 production | 1.88 | 0.0119 | Higher with LPS | 16 |
| GO:0140895 | cell surface toll-like receptor signaling pathway | 1.87 | 0.0121 | Higher with LPS | 27 |
| GO:0009612 | response to mechanical stimulus | 1.73 | 0.0121 | Higher with LPS | 31 |
| GO:0042113 | B cell activation | 1.63 | 0.0121 | Higher with LPS | 42 |
| GO:0042130 | negative regulation of T cell proliferation | 1.89 | 0.0121 | Higher with LPS | 17 |
| GO:0002700 | regulation of production of molecular mediator of immune response | 1.68 | 0.0121 | Higher with LPS | 30 |
| GO:0071621 | granulocyte chemotaxis | 1.85 | 0.0123 | Higher with LPS | 18 |
| GO:0072676 | lymphocyte migration | 1.85 | 0.0125 | Higher with LPS | 17 |
| GO:0071622 | regulation of granulocyte chemotaxis | 1.88 | 0.0126 | Higher with LPS | 16 |
| GO:0046636 | negative regulation of alpha-beta T cell activation | 1.87 | 0.0129 | Higher with LPS | 14 |
| GO:0070228 | regulation of lymphocyte apoptotic process | 1.87 | 0.0129 | Higher with LPS | 12 |
| GO:0090594 | inflammatory response to wounding | 1.96 | 0.0132 | Higher with LPS | 6 |
| GO:0002675 | positive regulation of acute inflammatory response | 1.96 | 0.0133 | Higher with LPS | 6 |
| GO:2000191 | regulation of fatty acid transport | 1.96 | 0.0136 | Higher with LPS | 11 |
| GO:0032609 | type II interferon production | 1.77 | 0.0142 | Higher with LPS | 22 |
| GO:0032649 | regulation of type II interferon production | 1.77 | 0.0142 | Higher with LPS | 22 |
| GO:0046641 | positive regulation of alpha-beta T cell proliferation | 1.95 | 0.0142 | Higher with LPS | 6 |
| GO:0045766 | positive regulation of angiogenesis | 1.74 | 0.0142 | Higher with LPS | 27 |
| GO:0032816 | positive regulation of natural killer cell activation | 1.93 | 0.0144 | Higher with LPS | 6 |
| GO:0045124 | regulation of bone resorption | 1.92 | 0.0144 | Higher with LPS | 13 |
| GO:0050886 | endocrine process | 1.90 | 0.0144 | Higher with LPS | 8 |
| GO:0031640 | killing of cells of another organism | 1.91 | 0.0145 | Higher with LPS | 10 |
| GO:0141061 | disruption of cell in another organism | 1.91 | 0.0145 | Higher with LPS | 10 |
| GO:0015718 | monocarboxylic acid transport | 1.79 | 0.0145 | Higher with LPS | 21 |
| GO:0034755 | iron ion transmembrane transport | 1.92 | 0.0145 | Higher with LPS | 6 |
| GO:0046850 | regulation of bone remodeling | 1.88 | 0.0149 | Higher with LPS | 13 |
| GO:0051928 | positive regulation of calcium ion transport | 1.80 | 0.0149 | Higher with LPS | 17 |
| GO:0060338 | regulation of type I interferon-mediated signaling pathway | 1.89 | 0.0150 | Higher with LPS | 15 |
| GO:0050832 | defense response to fungus | 1.87 | 0.0150 | Higher with LPS | 8 |
| GO:0002718 | regulation of cytokine production involved in immune response | 1.77 | 0.0151 | Higher with LPS | 25 |
| GO:1905521 | regulation of macrophage migration | 1.87 | 0.0152 | Higher with LPS | 10 |
| GO:0071347 | cellular response to interleukin-1 | 1.81 | 0.0152 | Higher with LPS | 19 |
| GO:0070555 | response to interleukin-1 | 1.78 | 0.0156 | Higher with LPS | 23 |

| GO ID | GO term | NES | Adjusted P | Direction | Leading-edge size |
| --- | --- | --- | --- | --- | --- |
| GO:0048514 | blood vessel morphogenesis | 1.53 | 0.0156 | Higher with LPS | 66 |
| GO:0042832 | defense response to protozoan | 1.95 | 0.0157 | Higher with LPS | 11 |
| GO:0032310 | prostaglandin secretion | 1.89 | 0.0157 | Higher with LPS | 8 |
| GO:0010884 | positive regulation of lipid storage | 1.94 | 0.0159 | Higher with LPS | 9 |
| GO:0070507 | regulation of microtubule cytoskeleton organization | -1.69 | 0.0159 | Lower with LPS | 36 |
| GO:0002367 | cytokine production involved in immune response | 1.76 | 0.0160 | Higher with LPS | 25 |
| GO:0043269 | regulation of monoatomic ion transport | 1.62 | 0.0161 | Higher with LPS | 39 |
| GO:0070229 | negative regulation of lymphocyte apoptotic process | 1.86 | 0.0162 | Higher with LPS | 8 |
| GO:0045165 | cell fate commitment | 1.70 | 0.0162 | Higher with LPS | 16 |
| GO:0002920 | regulation of humoral immune response | 1.91 | 0.0163 | Higher with LPS | 6 |
| GO:0032695 | negative regulation of interleukin-12 production | 1.92 | 0.0166 | Higher with LPS | 9 |
| GO:0032370 | positive regulation of lipid transport | 1.84 | 0.0166 | Higher with LPS | 14 |
| GO:0050672 | negative regulation of lymphocyte proliferation | 1.83 | 0.0166 | Higher with LPS | 18 |
| GO:1904018 | positive regulation of vasculature development | 1.73 | 0.0166 | Higher with LPS | 27 |
| GO:0043368 | positive T cell selection | 1.85 | 0.0167 | Higher with LPS | 8 |
| GO:0045058 | T cell selection | 1.88 | 0.0168 | Higher with LPS | 10 |
| GO:0043406 | positive regulation of MAP kinase activity | 1.88 | 0.0169 | Higher with LPS | 13 |
| GO:0002281 | macrophage activation involved in immune response | 1.92 | 0.0174 | Higher with LPS | 8 |
| GO:0010634 | positive regulation of epithelial cell migration | -1.90 | 0.0181 | Lower with LPS | 8 |
| GO:2000316 | regulation of T-helper 17 type immune response | 1.88 | 0.0181 | Higher with LPS | 11 |
| GO:0043372 | positive regulation of CD4-positive, alpha-beta T cell differentiation | 1.88 | 0.0186 | Higher with LPS | 9 |
| GO:0038061 | non-canonical NF-kappaB signal transduction | 1.71 | 0.0186 | Higher with LPS | 23 |
| GO:0002701 | negative regulation of production of molecular mediator of immune response | 1.93 | 0.0189 | Higher with LPS | 9 |
| GO:0001960 | negative regulation of cytokine-mediated signaling pathway | 1.82 | 0.0194 | Higher with LPS | 11 |
| GO:0070233 | negative regulation of T cell apoptotic process | 1.90 | 0.0195 | Higher with LPS | 6 |
| GO:0032733 | positive regulation of interleukin-10 production | 1.88 | 0.0195 | Higher with LPS | 9 |
| GO:0043030 | regulation of macrophage activation | 1.85 | 0.0195 | Higher with LPS | 11 |
| GO:0001525 | angiogenesis | 1.53 | 0.0197 | Higher with LPS | 60 |
| GO:2000319 | regulation of T-helper 17 cell differentiation | 1.91 | 0.0197 | Higher with LPS | 10 |
| GO:0006811 | monoatomic ion transport | 1.40 | 0.0197 | Higher with LPS | 75 |
| GO:0045577 | regulation of B cell differentiation | 1.87 | 0.0197 | Higher with LPS | 8 |
| GO:0010562 | positive regulation of phosphorus metabolic process | 1.53 | 0.0202 | Higher with LPS | 55 |
| GO:0045937 | positive regulation of phosphate metabolic process | 1.53 | 0.0202 | Higher with LPS | 55 |
| GO:0045779 | negative regulation of bone resorption | 1.86 | 0.0207 | Higher with LPS | 5 |
| GO:0046851 | negative regulation of bone remodeling | 1.86 | 0.0207 | Higher with LPS | 5 |

| GO ID | GO term | NES | Adjusted P | Direction | Leading-edge size |
| --- | --- | --- | --- | --- | --- |
| GO:0002444 | myeloid leukocyte mediated immunity | 1.75 | 0.0209 | Higher with LPS | 24 |
| GO:0032735 | positive regulation of interleukin-12 production | 1.82 | 0.0209 | Higher with LPS | 8 |
| GO:0030888 | regulation of B cell proliferation | 1.81 | 0.0217 | Higher with LPS | 12 |
| GO:0032732 | positive regulation of interleukin-1 production | 1.80 | 0.0217 | Higher with LPS | 16 |
| GO:0010720 | positive regulation of cell development | 1.52 | 0.0217 | Higher with LPS | 50 |
| GO:0045137 | development of primary sexual characteristics | 1.66 | 0.0224 | Higher with LPS | 25 |
| GO:0045624 | positive regulation of T-helper cell differentiation | 1.86 | 0.0225 | Higher with LPS | 7 |
| GO:0051133 | regulation of NK T cell activation | 1.85 | 0.0225 | Higher with LPS | 6 |
| GO:0046849 | bone remodeling | 1.78 | 0.0225 | Higher with LPS | 20 |
| GO:2000404 | regulation of T cell migration | 1.81 | 0.0225 | Higher with LPS | 10 |
| GO:0022617 | extracellular matrix disassembly | 1.91 | 0.0227 | Higher with LPS | 7 |
| GO:0045824 | negative regulation of innate immune response | 1.75 | 0.0227 | Higher with LPS | 22 |
| GO:1903532 | positive regulation of secretion by cell | 1.62 | 0.0239 | Higher with LPS | 28 |
| GO:0043410 | positive regulation of MAPK cascade | 1.54 | 0.0248 | Higher with LPS | 53 |
| GO:0042327 | positive regulation of phosphorylation | 1.54 | 0.0248 | Higher with LPS | 50 |
| GO:0006873 | intracellular monoatomic ion homeostasis | 1.49 | 0.0248 | Higher with LPS | 42 |
| GO:0070371 | ERK1 and ERK2 cascade | 1.59 | 0.0251 | Higher with LPS | 39 |
| GO:0141060 | disruption of anatomical structure in another organism | 1.85 | 0.0252 | Higher with LPS | 11 |
| GO:0002719 | negative regulation of cytokine production involved in immune response | 1.89 | 0.0253 | Higher with LPS | 8 |
| GO:0036336 | dendritic cell migration | 1.84 | 0.0253 | Higher with LPS | 9 |
| GO:0002224 | toll-like receptor signaling pathway | 1.72 | 0.0253 | Higher with LPS | 20 |
| GO:0006897 | endocytosis | 1.42 | 0.0257 | Higher with LPS | 142 |
| GO:0140894 | endolysosomal toll-like receptor signaling pathway | 1.84 | 0.0260 | Higher with LPS | 14 |
| GO:0032309 | icosanoid secretion | 1.90 | 0.0263 | Higher with LPS | 8 |
| GO:0006816 | calcium ion transport | 1.58 | 0.0263 | Higher with LPS | 43 |
| GO:0007267 | cell-cell signaling | 1.42 | 0.0263 | Higher with LPS | 78 |
| GO:0050871 | positive regulation of B cell activation | 1.80 | 0.0265 | Higher with LPS | 15 |
| GO:0043032 | positive regulation of macrophage activation | 1.87 | 0.0267 | Higher with LPS | 7 |
| GO:0002313 | mature B cell differentiation involved in immune response | 1.88 | 0.0270 | Higher with LPS | 7 |
| GO:0019915 | lipid storage | 1.73 | 0.0272 | Higher with LPS | 27 |
| GO:0170062 | nutrient storage | 1.73 | 0.0272 | Higher with LPS | 27 |
| GO:0010959 | regulation of metal ion transport | 1.58 | 0.0272 | Higher with LPS | 36 |
| GO:0050922 | negative regulation of chemotaxis | 1.86 | 0.0272 | Higher with LPS | 6 |
| GO:0034104 | negative regulation of tissue remodeling | 1.86 | 0.0272 | Higher with LPS | 5 |
| GO:2000406 | positive regulation of T cell migration | 1.85 | 0.0281 | Higher with LPS | 9 |

| GO ID | GO term | NES | Adjusted P | Direction | Leading-edge size |
| --- | --- | --- | --- | --- | --- |
| GO:2000516 | positive regulation of CD4-positive, alpha-beta T cell activation | 1.78 | 0.0281 | Higher with LPS | 9 |
| GO:0002821 | positive regulation of adaptive immune response | 1.69 | 0.0281 | Higher with LPS | 28 |
| GO:0032607 | interferon-alpha production | 1.89 | 0.0282 | Higher with LPS | 10 |
| GO:0032647 | regulation of interferon-alpha production | 1.89 | 0.0282 | Higher with LPS | 10 |
| GO:0071103 | DNA conformation change | -1.83 | 0.0286 | Lower with LPS | 6 |
| GO:0030003 | intracellular monoatomic cation homeostasis | 1.52 | 0.0286 | Higher with LPS | 42 |
| GO:1904996 | positive regulation of leukocyte adhesion to vascular endothelial cell | 1.85 | 0.0289 | Higher with LPS | 7 |
| GO:0032637 | interleukin-8 production | 1.79 | 0.0295 | Higher with LPS | 18 |
| GO:0032677 | regulation of interleukin-8 production | 1.79 | 0.0295 | Higher with LPS | 18 |
| GO:0072678 | T cell migration | 1.78 | 0.0295 | Higher with LPS | 19 |
| GO:0002705 | positive regulation of leukocyte mediated immunity | 1.69 | 0.0295 | Higher with LPS | 25 |
| GO:0031348 | negative regulation of defense response | 1.57 | 0.0295 | Higher with LPS | 54 |
| GO:0036230 | granulocyte activation | 1.79 | 0.0295 | Higher with LPS | 18 |
| GO:0031111 | negative regulation of microtubule polymerization or depolymerization | -1.84 | 0.0302 | Lower with LPS | 13 |
| GO:0051438 | regulation of ubiquitin-protein transferase activity | -1.77 | 0.0302 | Lower with LPS | 10 |
| GO:0062207 | regulation of pattern recognition receptor signaling pathway | 1.57 | 0.0302 | Higher with LPS | 36 |
| GO:0023061 | signal release | 1.52 | 0.0305 | Higher with LPS | 38 |
| GO:0009581 | detection of external stimulus | -1.80 | 0.0307 | Lower with LPS | 9 |
| GO:0009582 | detection of abiotic stimulus | -1.80 | 0.0307 | Lower with LPS | 9 |
| GO:0090713 | immunological memory process | 1.85 | 0.0318 | Higher with LPS | 8 |
| GO:0046209 | nitric oxide metabolic process | 1.71 | 0.0325 | Higher with LPS | 16 |
| GO:0045428 | regulation of nitric oxide biosynthetic process | 1.78 | 0.0334 | Higher with LPS | 13 |
| GO:0070227 | lymphocyte apoptotic process | 1.77 | 0.0334 | Higher with LPS | 18 |
| GO:2001239 | regulation of extrinsic apoptotic signaling pathway in absence of ligand | 1.82 | 0.0336 | Higher with LPS | 8 |
| GO:0010817 | regulation of hormone levels | 1.51 | 0.0336 | Higher with LPS | 38 |
| GO:0002768 | immune response-regulating cell surface receptor signaling pathway | 1.53 | 0.0339 | Higher with LPS | 79 |
| GO:0019233 | sensory perception of pain | 1.81 | 0.0340 | Higher with LPS | 10 |
| GO:0001934 | positive regulation of protein phosphorylation | 1.53 | 0.0340 | Higher with LPS | 48 |
| GO:0055080 | monoatomic cation homeostasis | 1.48 | 0.0340 | Higher with LPS | 46 |
| GO:0002275 | myeloid cell activation involved in immune response | 1.71 | 0.0350 | Higher with LPS | 30 |
| GO:0002335 | mature B cell differentiation | 1.80 | 0.0361 | Higher with LPS | 8 |
| GO:1904894 | positive regulation of receptor signaling pathway via STAT | 1.80 | 0.0363 | Higher with LPS | 4 |
| GO:0060008 | Sertoli cell differentiation | 1.80 | 0.0363 | Higher with LPS | 3 |
| GO:0031114 | regulation of microtubule depolymerization | -1.77 | 0.0364 | Lower with LPS | 10 |
| GO:0007162 | negative regulation of cell adhesion | 1.52 | 0.0364 | Higher with LPS | 38 |

| GO ID | GO term | NES | Adjusted P | Direction | Leading-edge size |
|---|---|---|---|---|---|
| GO:1903531 | negative regulation of secretion by cell | 1.77 | 0.0367 | Higher with LPS | 18 |
| GO:0044804 | nucleophagy | -1.77 | 0.0369 | Lower with LPS | 9 |
| GO:0002407 | dendritic cell chemotaxis | 1.86 | 0.0372 | Higher with LPS | 6 |
| GO:0140374 | antiviral innate immune response | 1.71 | 0.0372 | Higher with LPS | 17 |
| GO:0060761 | negative regulation of response to cytokine stimulus | 1.74 | 0.0377 | Higher with LPS | 21 |
| GO:0008284 | positive regulation of cell population proliferation | 1.39 | 0.0377 | Higher with LPS | 80 |
| GO:0048660 | regulation of smooth muscle cell proliferation | 1.67 | 0.0381 | Higher with LPS | 19 |
| GO:0001912 | positive regulation of leukocyte mediated cytotoxicity | 1.73 | 0.0384 | Higher with LPS | 16 |
| GO:0050801 | monoatomic ion homeostasis | 1.47 | 0.0390 | Higher with LPS | 46 |
| GO:1902106 | negative regulation of leukocyte differentiation | 1.70 | 0.0397 | Higher with LPS | 23 |
| GO:0048659 | smooth muscle cell proliferation | 1.65 | 0.0397 | Higher with LPS | 19 |
| GO:0002832 | negative regulation of response to biotic stimulus | 1.64 | 0.0397 | Higher with LPS | 27 |
| GO:0140105 | interleukin-10-mediated signaling pathway | 1.84 | 0.0403 | Higher with LPS | 6 |
| GO:0019725 | cellular homeostasis | 1.37 | 0.0411 | Higher with LPS | 62 |
| GO:0002440 | production of molecular mediator of immune response | 1.56 | 0.0416 | Higher with LPS | 32 |
| GO:0048878 | chemical homeostasis | 1.34 | 0.0420 | Higher with LPS | 70 |
| GO:1904994 | regulation of leukocyte adhesion to vascular endothelial cell | 1.83 | 0.0421 | Higher with LPS | 7 |
| GO:0006869 | lipid transport | 1.53 | 0.0422 | Higher with LPS | 42 |
| GO:0009620 | response to fungus | 1.78 | 0.0423 | Higher with LPS | 10 |
| GO:0097062 | dendritic spine maintenance | -1.78 | 0.0429 | Lower with LPS | 6 |
| GO:0046638 | positive regulation of alpha-beta T cell differentiation | 1.75 | 0.0432 | Higher with LPS | 14 |
| GO:0006812 | monoatomic cation transport | 1.38 | 0.0438 | Higher with LPS | 66 |
| GO:1903624 | regulation of DNA catabolic process | 1.78 | 0.0443 | Higher with LPS | 3 |
| GO:0045454 | cell redox homeostasis | -1.76 | 0.0443 | Lower with LPS | 13 |
| GO:0032368 | regulation of lipid transport | 1.71 | 0.0443 | Higher with LPS | 20 |
| GO:0008593 | regulation of Notch signaling pathway | 1.70 | 0.0446 | Higher with LPS | 16 |
| GO:0042430 | indole-containing compound metabolic process | 1.78 | 0.0448 | Higher with LPS | 8 |
| GO:0001570 | vasculogenesis | 1.77 | 0.0450 | Higher with LPS | 15 |
| GO:0035456 | response to interferon-beta | 1.77 | 0.0450 | Higher with LPS | 10 |
| GO:0097061 | dendritic spine organization | -1.73 | 0.0451 | Lower with LPS | 11 |
| GO:0002711 | positive regulation of T cell mediated immunity | 1.71 | 0.0451 | Higher with LPS | 18 |
| GO:0002708 | positive regulation of lymphocyte mediated immunity | 1.63 | 0.0451 | Higher with LPS | 23 |
| GO:0055078 | sodium ion homeostasis | 1.81 | 0.0454 | Higher with LPS | 5 |
| GO:0008406 | gonad development | 1.60 | 0.0461 | Higher with LPS | 24 |
| GO:0070232 | regulation of T cell apoptotic process | 1.79 | 0.0464 | Higher with LPS | 9 |

| GO ID | GO term | NES | Adjusted P | Direction | Leading-edge size |
| --- | --- | --- | --- | --- | --- |
| GO:0030534 | adult behavior | -1.74 | 0.0479 | Lower with LPS | 15 |
| GO:0034220 | monoatomic ion transmembrane transport | 1.35 | 0.0487 | Higher with LPS | 59 |
| GO:0001944 | vasculature development | 1.40 | 0.0490 | Higher with LPS | 74 |
| GO:0061668 | mitochondrial ribosome assembly | -1.78 | 0.0491 | Lower with LPS | 6 |
| GO:0006968 | cellular defense response | 1.76 | 0.0491 | Higher with LPS | 7 |
| GO:1905523 | positive regulation of macrophage migration | 1.80 | 0.0491 | Higher with LPS | 9 |
| GO:0010883 | regulation of lipid storage | 1.71 | 0.0496 | Higher with LPS | 20 |

#### 1B. LPS versus untreated: the 19 sets lower with LPS (negative NES), with leading-edge genes

| GO ID | GO term | NES | Adjusted P | Leading-edge size | Leading-edge genes |
|---|---|---|---|---|---|
| GO:0031109 | microtubule polymerization or depolymerization | -2.01 | 0.0010 | 40 | *TOGARAM1, DYRK1A, CEP192, HDGFL3, TAOK1, MZT1, NEDD1, KIF2A, CAMSAP2, HAUS3, HAUS2, PRUNE1, SPAST, GIT1, NUMA1, RANBP9, MAP4, NCKAP5L, TUBGCP3, AKAP9, BLOC1S2, FES, ATXN7, CDKN1B, CCDC88C, MID1IP1, CCSAP, PAK1, NDEL1, TUBGCP4, FKBP4, TUBG1, CAMSAP1, SNCA, TTBK2, TBCD, MAPRE2, CKAP2, WDR47, FBXO5* |
| GO:0007019 | microtubule depolymerization | -1.93 | 0.0101 | 13 | *HDGFL3, TAOK1, KIF2A, CAMSAP2, SPAST, NCKAP5L, ATXN7, CCDC88C, MID1IP1, CCSAP, TTBK2, CKAP2, WDR47* |
| GO:0010634 | positive regulation of epithelial cell migration | -1.90 | 0.0181 | 8 | *TGFBR2, DOCK5, ARHGAP5, MAPRE2, PTK2, EPB41L5, PLCG1, HBEGF* |
| GO:0031110 | regulation of microtubule polymerization or depolymerization | -1.88 | 0.0105 | 26 | *TOGARAM1, DYRK1A, HDGFL3, TAOK1, CAMSAP2, HAUS3, HAUS2, PRUNE1, SPAST, GIT1, NUMA1, AKAP9, FES, ATXN7, CDKN1B, CCDC88C, MID1IP1, PAK1, FKBP4, CAMSAP1, SNCA, TTBK2, TBCD, MAPRE2, CKAP2, WDR47* |
| GO:0031111 | negative regulation of microtubule polymerization or depolymerization | -1.84 | 0.0302 | 13 | *DYRK1A, HDGFL3, TAOK1, CAMSAP2, ATXN7, CCDC88C, MID1IP1, FKBP4, SNCA, TTBK2, TBCD, CKAP2, WDR47* |
| GO:0071103 | DNA conformation change | -1.83 | 0.0286 | 6 | *TDRD3, TOP1, HMGB1, HMGB3, HMGB2, HHEX* |
| GO:0009581 | detection of external stimulus | -1.80 | 0.0307 | 9 | *GNGT2, CXCR4, FYN, CEP250, WDR47, PTK2, BACE1, GNA11, NGFR* |
| GO:0009582 | detection of abiotic stimulus | -1.80 | 0.0307 | 9 | *GNGT2, CXCR4, FYN, CEP250, WDR47, PTK2, BACE1, GNA11, NGFR* |
| GO:0061668 | mitochondrial ribosome assembly | -1.78 | 0.0491 | 6 | *DHX30, MRM2, NGRN, NOA1, MRPS2, MPV17L2* |
| GO:0097062 | dendritic spine maintenance | -1.78 | 0.0429 | 6 | *PRNP, VPS35, FYN, INSR, PICK1, IGF1R* |
| GO:0044804 | nucleophagy | -1.77 | 0.0369 | 9 | *ATG2A, ATG5, SNX30, ATG2B, WIPI2, ULK1, SNX7, ULK2, WIPI1* |
| GO:0051438 | regulation of ubiquitin-protein transferase activity | -1.77 | 0.0302 | 10 | *LIMK1, BTRC, ARRDC4, ARRDC3, FEM1B, PINK1, BMI1, TRIB3, FBXO5, CDC20* |
| GO:0031114 | regulation of microtubule depolymerization | -1.77 | 0.0364 | 10 | *HDGFL3, TAOK1, CAMSAP2, SPAST, ATXN7, CCDC88C, MID1IP1, TTBK2, CKAP2, WDR47* |
| GO:0045454 | cell redox homeostasis | -1.76 | 0.0443 | 13 | *PRDX2, GIT1, NNT, APEX1, GLRX5, CHD6, DDIT3, GCLC, GSR, PRDX6, GLRX2, TXNRD1, HVCN1* |
| GO:0030534 | adult behavior | -1.74 | 0.0479 | 15 | *VPS13A, CHD7, ARRB2, FADD, CHRNB1, BBS4, CCND2, NR4A2, ABHD12, SNCA, AGTPBP1, WDR47, PBX3, EPS8, SLC7A11* |
| GO:0097061 | dendritic spine organization | -1.73 | 0.0451 | 11 | *PRNP, VPS35, STAU2, SIPA1L1, FYN, INSR, PICK1, SLC30A1, TIAM1, BAIAP2, IGF1R* |
| GO:0070507 | regulation of microtubule cytoskeleton organization | -1.69 | 0.0159 | 36 | *SENP6, HDGFL3, TAOK1, RAE1, CAMSAP2, HAUS3, HAUS2, PRUNE1, SPAST, GSK3B, ROCK1, GIT1, NUMA1, AKAP9, FES, ATXN7, CDKN1B, CCDC88C, PKD1, RCC1, MID1IP1, CCSAP, MARK2, PAK1, FKBP4, CAMSAP1, SNCA, TTBK2, DIXDC1, TBCD, MAPRE2, CKAP2, WDR47, TACC3, CEP97, TRAF3IP1* |

| GO ID | GO term | NES | Adjusted P | Leading-edge size | Leading-edge genes |
| --- | --- | --- | --- | --- | --- |
| GO:0000226 | microtubule cytoskeleton organization | -1.64 | 3.52E-4 | 95 | *ZW10, HAUS3, DYNC1LI2, ATXN3, HAUS2, DOCK7, PRUNE1, SPAST, LSM14A, SUN1, GSK3B, TBCB, AXIN1, ROCK1, DISC1, GIT1, TRIM37, NUMA1, RANBP9, MAP4, NCKAP5L, TUBGCP3, AKAP9, PIBF1, INTS13, CLIP4, DNM2, BLOC1S2, KATNBL1, FES, ATXN7, UBE2B, TACC1, ABRAXAS1, SBDS, ABRAXAS2, NUSAP1, CDKN1B, CEP44, AURKA, CCDC88C, KIAA0753, PCM1, PKD1, RCC1, MID1IP1, TTLL5, CCSAP, FAM110A, LMNA, MARK2, PAK1, NEK7, NDEL1, ROCK2, SUGT1, DNAAF2, CALML4, TUBGCP4, BBS4, FKBP4, TUBG1, GADD45A, LZTS2, DST, ENKD1, INCENP, EZR, CAMSAP1, KIF3A, CEP152, PRC1, XPO1, ALMS1, SNCA, TTBK2, DIXDC1, TBCD, MAPRE2, SPIRE1, CKAP2, CEP250, WDR47, KIZ, RGS14, TACC3, TUBA4A, FBXO5, GAS2L3, DAG1, CEP97, CCDC170, SAPCD2, CDC20, TRAF3IP1* |
| GO:0007017 | microtubule-based process | -1.55 | 0.0011 | 126 | *ZW10, HAUS3, DYNC1LI2, ATXN3, HAUS2, DOCK7, PRUNE1, SPAST, LSM14A, SUN1, GSK3B, ARL8A, TBCB, AXIN1, ROCK1, DISC1, GIT1, TRIM37, CFAP20, NUMA1, RANBP9, MAP4, NCKAP5L, TUBGCP3, AKAP9, PIBF1, INTS13, CLIP4, VPS13A, VDAC3, RHOT1, DPCD, DNM2, BLOC1S2, HSPB1, KATNBL1, FES, ATXN7, UBE2B, KIF1B, TACC1, ABRAXAS1, KIF16B, KIF13A, SBDS, BORCS6, ABRAXAS2, NUSAP1, CDKN1B, ATG5, CEP44, AURKA, CCDC88C, KIAA0753, PCM1, PKD1, ING2, STAU2, RCC1, NPHP4, RFX3, MID1IP1, TTLL5, CCSAP, FAM110A, LMNA, MARK2, PAK1, NEK7, ATG16L1, NDEL1, ROCK2, SUGT1, DNAAF2, CALML4, TUBGCP4, IFT27, BBS4, FKBP4, TUBG1, GADD45A, ARHGAP21, LZTS2, DST, ENKD1, IFT43, DYNLL2, INCENP, BLOC1S3, EZR, CAMSAP1, KIF3A, SOD1, CEP152, PRC1, XPO1, ALMS1, SNCA, CFAP298, TTBK2, DIXDC1, TBCD, KIF21B, MAPRE2, SPIRE1, AGTPBP1, CKAP2, CEP250, ARL3, KIF27, WDR47, KIZ, RGS14, DYNLL1, TACC3, TUBA4A, FBXO5, GAS2L3, DAG1, CEP97, KLHL42, CCDC170, SAPCD2, CDC20, CILK1, TRAF3IP1* |

#### 1C. LPS versus LPS + RvD2: all 25 significant sets (all enriched toward LPS alone), with leading-edge genes

| GO ID | GO term | NES | Adjusted P | Leading-edge size | Leading-edge genes |
| --- | --- | --- | --- | --- | --- |
| GO:0051607 | defense response to virus | 1.88 | 0.0013 | 80 | *IL12B, IFIT1, RSAD2, HERC5, DDX60, OAS3, SHFL, PARP9, IFIT5, UNC93B1, OAS2, DDX60L, CHMP3, ACOD1, NLRC5, TRIM56, APOBEC3G, BNIP3, BCL2, IFI6, CXCL10, IRF7, MARCHF2, CNOT7, IRF5, IL12RB1, SLFN11, ABCF3, CLPB, IL27, MAVS, STAT2, TRAF3IP2, STAT1, BECN1, TRIM5, CREB3, HYAL2, OASL, TLR2, APOBEC3A, TREX1, IFIT3, IFI44L, TRIM34, SPN, MX1, DTX3L, ISG15, MX2, UNC13D, ERCC6, LILRB1, IL10RB, TRIM25, SAMHD1, BCL2L1, ATG7, IFIT2, MYD88, VAPB, UBE2N, DHX9, HCFC2, TRIM21, ADARB1, GBP1, ILF3, TICAM1, PDE12, IL23A, PML, BNIP3L, EIF2AK2, ZC3HAV1, IFITM1, IKBKE, GBP3, EXOC1, OAS1* |
| GO:0009615 | response to virus | 1.78 | 0.0034 | 89 | *IL12B, IFIT1, RSAD2, HERC5, DDX60, OAS3, SHFL, PARP9, IFIT5, UNC93B1, OAS2, DDX60L, CHMP3, ACOD1, NLRC5, TRIM56, APOBEC3G, BNIP3, BCL2, IFI6, CXCL10, IRF7, MARCHF2, CCL19, CNOT7, IRF5, IL12RB1, SLFN11, ABCF3, CLPB, IL27, XPR1, CCL5, MAVS, STAT2, BAX, TRAF3IP2, STAT1, BECN1, GBF1, TRIM5, CREB3, HYAL2, OASL, SMPD1, TLR2, APOBEC3A, TREX1, IFIT3, IFI44L, TRIM34, SPN, MX1, DTX3L, ISG15, CHUK, MX2, UNC13D, ERCC6, LILRB1, IL10RB, TRIM25, SAMHD1, BCL2L1, ATG7, LGALS9, IFIT2, MYD88, VAPB, UBE2N, DHX9, HCFC2, TRIM21, ADARB1, LGALS8, GBP1, ILF3, IFI44, TICAM1, PDE12, IL23A, PML, BNIP3L, EIF2AK2, ZC3HAV1, IFITM1, IKBKE, ITGB8, GBP3* |
| GO:0045069 | regulation of viral genome replication | 2.08 | 0.0034 | 31 | *IFIT1, RSAD2, OAS3, SHFL, IFIT5, OAS2, APOBEC3G, BCL2, CNOT7, CCL5, MAVS, DDB1, OASL, APOBEC3A, PPIE, MX1, ISG15, RAD23A, N4BP1, VAPB, STAU1, ADARB1, ILF3, PDE12, EIF2AK2, ZC3HAV1, IFITM1, OAS1, IFI16, IFIH1, ISG20* |
| GO:0019079 | viral genome replication | 1.99 | 0.0086 | 37 | *IFIT1, RSAD2, ATG16L2, OAS3, SHFL, IFIT5, OAS2, APOBEC3G, BCL2, TBC1D20, YTHDC2, CNOT7, CCL5, MAVS, DDB1, OASL, APOBEC3A, PPIE, MX1, ISG15, CCL2, RAD23A, CTBP1, N4BP1, VAPB, STAU1, ADARB1, ILF3, PDE12, EIF2AK2, ZC3HAV1, IFITM1, OAS1, NUCKS1, IFI16, IFIH1, ISG20* |
| GO:0016032 | viral process | 1.71 | 0.0117 | 81 | *IFIT1, RSAD2, ATG16L2, CLEC5A, WWP2, OAS3, SHFL, PARP9, IFIT5, TRIM14, OAS2, CHMP3, APOBEC3G, MGAT4A, DYNLT1, BCL2, TFRC, TBC1D20, YTHDC2, IRF7, CNOT7, TPCN2, MCTS1, PSMC3, VPS4A, XPR1, CCL5, HEXIM1, MAVS, EIF3B, CD80, MGAT2, LDLR, STAT1, DDB1, CBL, NUP153, TRIM5, CREB3, HYAL2, OASL, SMPD1, DENR, APOBEC3A, CCNT1, VPS18, PPIE, SIGLEC1, CCR5, CSF1R, CTDP1, MX1, ISG15, LAMP3, TRIM25, CCL2, RAD23A, PRMT1, ST3GAL2, CTBP1, N4BP1, CHMP1A, GTF2B, LGALS9, ANPEP, SPCS1, VAPB, STAU1, DHX9, HCFC2, TRIM21, ADARB1, ILF3, PDE12, TNFRSF14, EIF2AK2, ZC3HAV1, IFITM1, IGF2R, SLC52A2, LARP7* |
| GO:0090026 | positive regulation of monocyte chemotaxis | 2.09 | 0.0135 | 8 | *CCR2, PLA2G7, CX3CR1, MOSPD2, CXCL10, CCL5, CREB3, APP* |
| GO:1902902 | negative regulation of autophagosome assembly | 2.07 | 0.0135 | 7 | *SCFD1, FEZ1, SEC22B, NUPR1, LRRK2, BECN1, PHF23* |
| GO:0002548 | monocyte chemotaxis | 2.07 | 0.0135 | 11 | *CCL23, CCR2, PLA2G7, FLT1, CX3CR1, MOSPD2, CXCL10, CCL5, CREB3, APP, CCL2* |
| GO:0050792 | regulation of viral process | 1.90 | 0.0135 | 42 | *IFIT1, RSAD2, OAS3, SHFL, IFIT5, TRIM14, OAS2, APOBEC3G, DYNLT1, BCL2, TBC1D20, CNOT7, VPS4A, CCL5, HEXIM1, MAVS, STAT1, DDB1, TRIM5, OASL, SMPD1, APOBEC3A, PPIE, MX1, ISG15, LAMP3, TRIM25, RAD23A, N4BP1, LGALS9, VAPB, STAU1, DHX9, TRIM21, ADARB1, ILF3, PDE12, EIF2AK2, ZC3HAV1, IFITM1, LARP7, OAS1* |

| GO ID | GO term | NES | Adjusted P | Leading-edge size | Leading-edge genes |
| --- | --- | --- | --- | --- | --- |
| GO:0006626 | protein targeting to mitochondrion | 1.90 | 0.0135 | 33 | *GRPEL1, TIMM10B, HAX1, PMPCA, TIMM21, RHOU, SAE1, SREBF1, TOMM6, TOMM40, MTCH1, LRRK2, TIMM17A, TIMM50, TRMT10B, MFN2, ROMO1, TIMM10, MTERF4, ATG13, PARL, LMAN1, FBXW7, TIMM8B, TOMM40L, TOMM5, BNIP3L, PRKAA1, SAMM50, FIS1, PIN1, MTCH2, SREBF2* |
| GO:0034097 | response to cytokine | 1.56 | 0.0135 | 146 | *IL12B, IFIT1, IL10, CCL23, HAX1, INHBA, CCR2, FLT1, LILRA1, UPF1, OAS3, SHFL, ADAM9, RNMT, WNT5A, CX3CR1, TUBA1B, DOCK8, TNFSF13B, PARP9, FCAR, LILRA6, PPP3CB, OAS2, HK2, ACOD1, NLRC5, TRIM56, KDM3A, TRADD, BCL2, TFRC, CXCL10, YTHDC2, IRF7, CHI3L1, PADI2, PFKP, CD38, CCL19, IL1A, CNOT7, IRF5, ARID5B, IL12RB1, PNPT1, NR1H3, CCL5, MYNN, SPP1, MAVS, THBS1, MKKS, SIRT1, STAT2, PCK2, CIITA, TRAF3IP2, STAT1, TUBA1A, CMKLR1, CBL, APPL2, IL2RG, NFATC1, HYAL2, OASL, PTP4A3, SMPD1, TLR2, TREX1, IL1RAP, AGPAT1, CNOT9, SELL, RPS6KB1, CSF3, CASP8, APPL1, CCR5, CSF1R, UGCG, APP, SRSF7, MX1, IL1RN, ISG15, NFAT5, CHUK, LAMP3, CORO1A, MX2, CCRL2, RIPOR2, MTHFR, B3GNT2, LILRB1, IL10RB, RIPK1, CD274, RRAGA, TRIM25, CCL2, SAMHD1, CD14, LILRA5, BCL2L1, IL7, XAF1, LGALS9, KLHL20, GIGYF2, MYD88, BAD, POLR1F, AGPAT2, DHX9, PIGA, TRIM21, UBE2G2, CXCL16, GBP1, SHARPIN, PIAS4, CYP1B1, PDE12, IRAK4, JAK3, TNFRSF14, PML, XIAP, EIF2AK2, IFITM1, IKBKE, PARP14, GBP3, SNX10, PTPN2, PLCB1, OAS1, TAF9, IL18BP, GPS2, ACSL1, PTPRJ, MRAS* |
| GO:1901652 | response to peptide | 1.55 | 0.0135 | 146 | *IL12B, IFIT1, IL10, CCL23, HAX1, INHBA, CCR2, FLT1, LILRA1, UPF1, OAS3, SHFL, ADAM9, RNMT, WNT5A, CX3CR1, TUBA1B, DOCK8, TNFSF13B, PARP9, FCAR, LILRA6, PPP3CB, OAS2, HK2, ACOD1, NLRC5, TRIM56, KDM3A, TRADD, BCL2, TFRC, CXCL10, YTHDC2, IRF7, CHI3L1, PADI2, PFKP, CD38, CCL19, IL1A, CNOT7, IRF5, ARID5B, IL12RB1, PNPT1, NR1H3, CCL5, MYNN, SPP1, MAVS, THBS1, MKKS, SIRT1, STAT2, PCK2, CIITA, TRAF3IP2, STAT1, TUBA1A, CMKLR1, CBL, APPL2, IL2RG, NFATC1, HYAL2, OASL, PTP4A3, SMPD1, TLR2, TREX1, IL1RAP, AGPAT1, CNOT9, SELL, RPS6KB1, CSF3, CASP8, APPL1, CCR5, CSF1R, UGCG, APP, SRSF7, MX1, IL1RN, ISG15, NFAT5, CHUK, LAMP3, CORO1A, MX2, CCRL2, RIPOR2, MTHFR, B3GNT2, LILRB1, IL10RB, RIPK1, CD274, RRAGA, TRIM25, CCL2, SAMHD1, CD14, LILRA5, BCL2L1, IL7, XAF1, LGALS9, KLHL20, GIGYF2, MYD88, BAD, POLR1F, AGPAT2, DHX9, PIGA, TRIM21, UBE2G2, CXCL16, GBP1, SHARPIN, PIAS4, CYP1B1, PDE12, IRAK4, JAK3, TNFRSF14, PML, XIAP, EIF2AK2, IFITM1, IKBKE, PARP14, GBP3, SNX10, PTPN2, PLCB1, OAS1, TAF9, IL18BP, GPS2, ACSL1, PTPRJ, MRAS* |
| GO:0090025 | regulation of monocyte chemotaxis | 2.09 | 0.0160 | 8 | *CCR2, PLA2G7, CX3CR1, MOSPD2, CXCL10, CCL5, CREB3, APP* |
| GO:0006613 | cotranslational protein targeting to membrane | 2.06 | 0.0160 | 10 | *SRP9, SRPRA, SRPRB, SIL1, SRP54, SRP19, RN7SL1, SRP68, SEC61A1, SRP72* |
| GO:0045071 | negative regulation of viral genome replication | 2.00 | 0.0160 | 22 | *IFIT1, RSAD2, OAS3, SHFL, IFIT5, OAS2, APOBEC3G, CCL5, MAVS, OASL, APOBEC3A, MX1, ISG15, N4BP1, ILF3, EIF2AK2, ZC3HAV1, IFITM1, OAS1, IFI16, IFIH1, ISG20* |

| GO ID | GO term | NES | Adjusted P | Leading-edge size | Leading-edge genes |
| --- | --- | --- | --- | --- | --- |
| GO:0009617 | response to bacterium | 1.63 | 0.0160 | 137 | *IL12B, IL10, HAMP, MIF, CMPK2, UPF1, OAS3, CD1D, ADAM9, WNT5A, CX3CR1, FCAR, OAS2, LY86, ACOD1, NLRC5, HERC6, BNIP3, TUSC2, CXCL10, MARCHF2, LPL, IL1A, IRF5, SCIMP, IL27, NR1H3, IDO1, MAVS, CD80, HDAC5, PCK2, TRIM5, TLR1, TNIP3, STAB1, TLR2, C3, RPS6KB1, PLCG2, CSF3, CASP8, CCR5, P2RX7, APP, TAP2, SPN, ADGRB1, ERAP1, S100A8, PI3, ISG15, ROMO1, LILRB1, CD274, CCL2, PTGIR, MR1, GSDMD, AKAP8, SASH1, CD14, CFB, PPM1D, LGALS9, S100A9, MYD88, PPARD, LRG1, ADM, RBCK1, RNF213, SEH1L, CYBA, TLR5, TENT5A, ANKRD17, PAF1, GBP1, SHARPIN, IFI44, TICAM1, IRAK4, TNFRSF14, IL23A, CD36, SYT11, XIAP, GBP3, OAS1, ITGAM, IL18BP, CFD, BCL10, MAPKBP1, SMAD6, RNF5, SLC11A1, CDK19, AKIRIN2, PRPF8, SELENOW, LSM5, ABL1, LIAS, NFKBIB, CFP, OTUD5, DHX58, IL6, NOD2, KMO, IL27RA, SHC1, HADHB, NLRC4, PRDX3, CD68, HAVCR2, SERPINE1, TNFRSF1B, PLAC8, LILRB2, CNP, CDC73, MAPK3, S100A12, FER, RNF31, CHMP5, AKT1, RASGRP4, PTGER4, PRKCE, FBXO3, SNCA, TIFAB* |
| GO:0002230 | positive regulation of defense response to virus by host | 2.02 | 0.0232 | 12 | *IL12B, PARP9, APOBEC3G, IL12RB1, IL27, MAVS, TRAF3IP2, STAT1, CREB3, DTX3L, ERCC6, LILRB1* |
| GO:1903900 | regulation of viral life cycle | 1.89 | 0.0232 | 34 | *IFIT1, RSAD2, OAS3, SHFL, IFIT5, OAS2, APOBEC3G, BCL2, CNOT7, VPS4A, CCL5, MAVS, DDB1, TRIM5, OASL, SMPD1, APOBEC3A, PPIE, MX1, ISG15, LAMP3, TRIM25, RAD23A, N4BP1, LGALS9, VAPB, STAU1, TRIM21, ADARB1, ILF3, PDE12, EIF2AK2, ZC3HAV1, IFITM1* |
| GO:0070585 | protein localization to mitochondrion | 1.79 | 0.0232 | 42 | *GRPEL1, TIMM10B, HAX1, PMPCA, HK2, TIMM21, RHOU, SAE1, SREBF1, MAVS, TOMM6, TOMM40, BAX, MTCH1, LRRK2, TIMM17A, TIMM50, TRMT10B, MFN2, ISG15, ROMO1, TIMM10, MTERF4, ATG13, PARL, LMAN1, FBXW7, TIMM8B, TOMM40L, TOMM5, BNIP3L, PRKAA1, SAMM50, FIS1, PIN1, MTCH2, SREBF2, COX18, GSK3A, HK1, HSPA4, TMEM126A* |
| GO:0019058 | viral life cycle | 1.70 | 0.0232 | 59 | *IFIT1, RSAD2, ATG16L2, CLEC5A, WWP2, OAS3, SHFL, IFIT5, OAS2, CHMP3, APOBEC3G, DYNLT1, BCL2, TFRC, TBC1D20, YTHDC2, CNOT7, TPCN2, VPS4A, XPR1, CCL5, MAVS, CD80, LDLR, DDB1, CBL, NUP153, TRIM5, HYAL2, OASL, SMPD1, APOBEC3A, VPS18, PPIE, SIGLEC1, CCR5, MX1, ISG15, LAMP3, TRIM25, CCL2, RAD23A, CTBP1, N4BP1, CHMP1A, LGALS9, ANPEP, SPCS1, VAPB, STAU1, TRIM21, ADARB1, ILF3, PDE12, TNFRSF14, EIF2AK2, ZC3HAV1, IFITM1, SLC52A2* |
| GO:0006734 | NADH metabolic process | 1.98 | 0.0394 | 9 | *HK2, GPD2, SLC25A13, PFKP, PFKL, PCK2, SLC25A11, HK3, TPI1* |
| GO:0006614 | SRP-dependent cotranslational protein targeting to membrane | 1.97 | 0.0394 | 9 | *SRP9, SRPRA, SRPRB, SRP54, SRP19, RN7SL1, SRP68, SEC61A1, SRP72* |
| GO:0051592 | response to calcium ion | 1.87 | 0.0400 | 16 | *TRPM2, ADAM9, WNT5A, MICU2, PKD2, SLC25A13, MCOLN1, CAMK2D, THBS1, TUBA1A, SMPD1, PLCG2, ADD1, P2RX7, APP, NCSTN* |
| GO:0071345 | cellular response to cytokine stimulus | 1.47 | 0.0400 | 88 | *IL12B, IFIT1, IL10, CCL23, HAX1, INHBA, CCR2, FLT1, LILRA1, UPF1, OAS3, RNMT, WNT5A, CX3CR1, TUBA1B, DOCK8, TNFSF13B, PARP9, FCAR, LILRA6, OAS2, HK2, ACOD1, NLRC5, TRIM56, KDM3A, TRADD, TFRC, CXCL10, IRF7, CHI3L1, PADI2, PFKP, CCL19, IL1A, CNOT7, IRF5, ARID5B, IL12RB1, PNPT1, NR1H3, CCL5, MYNN, MAVS, THBS1, MKKS, SIRT1, STAT2, PCK2, TRAF3IP2, STAT1, CMKLR1, CBL, APPL2, IL2RG, NFATC1, HYAL2, OASL, PTP4A3, TLR2, TREX1, IL1RAP, AGPAT1, CNOT9, RPS6KB1, CSF3, CASP8, APPL1, CCR5, CSF1R, UGCG, SRSF7, MX1, IL1RN, ISG15, NFAT5, CHUK, CORO1A, CCRL2, RIPOR2, B3GNT2, LILRB1, IL10RB, RIPK1, RRAGA, TRIM25, CCL2, SAMHD1* |

| GO ID | GO term | NES | Adjusted P | Leading-edge size | Leading-edge genes |
| --- | --- | --- | --- | --- | --- |
| GO:0019221 | cytokine-mediated signaling pathway | 1.59 | 0.0442 | 60 | *IL12B, IL10, CCL23, HAX1, INHBA, CCR2, FLT1, LILRA1, OAS3, WNT5A, CX3CR1, TNFSF13B, PARP9, LILRA6, OAS2, NLRC5, TRIM56, TRADD, CXCL10, IRF7, PADI2, CCL19, IL1A, CNOT7, IRF5, IL12RB1, NR1H3, CCL5, MAVS, MKKS, SIRT1, STAT2, TRAF3IP2, STAT1, CMKLR1, CBL, APPL2, IL2RG, OASL, TREX1, IL1RAP, AGPAT1, CNOT9, CSF3, CASP8, APPL1, CCR5, CSF1R, UGCG, MX1, IL1RN, ISG15, CHUK, CCRL2, LILRB1, IL10RB, RIPK1, RRAGA, CCL2, SAMHD1* |

**1D. RvD2 versus untreated: none of the 4,196 tested sets was significant (minimum adjusted P = 0.247).**

### Supplementary Table 2. Genes with the largest LPS effects in intermediate monocytes that RvD2 cotreatment reversed

Genes were taken from the 87 genes selected from the volcano plots of the three subsets (Fig. 3D). Listed are the 33 genes with an LPS effect of at least 2-fold (|log2 LPS versus untreated| ≥ 1), a difference of at least 10 percentage points in the proportion of cells expressing the gene, expression in at least 10% of cells in the higher group, and a reversal index ≥ 0.5, plus EREG, the one gene raised by RvD2 cotreatment. Mean expr., mean expression (non-log scale) from the dot-plot summary; % cells, proportion of cells expressing the gene. Log2 ratios use a pseudocount of 0.05. Reversal index = −(log2 LPS + RvD2 versus LPS) / (log2 LPS versus untreated); 1 indicates complete reversal of the LPS effect. The intermediate LPS + RvD2 group contained far fewer cells than the LPS group, so values in that group have lower precision. Genes are ordered by response class, then by size of the LPS effect.

| Gene | Direction in LPS | Response class | Mean expr. Untreated | Mean expr. LPS | Mean expr. LPS + RvD2 | Mean expr. RvD2 | % cells Untreated | % cells LPS | % cells LPS + RvD2 | % cells RvD2 | log2 LPS vs Untreated | log2 LPS + RvD2 vs LPS | Reversal index |
|---|---|---|---|---|---|---|---|---|---|---|---|---|---|
| *IDO1* | up | Full reversal | 0.000 | 2.632 | 0.000 | 0.002 | 0.0 | 54.2 | 0.0 | 0.2 | 5.75 | -5.75 | 1.00 |
| *NGFR* | down | Full reversal | 0.813 | 0.000 | 0.967 | 1.092 | 28.0 | 0.0 | 29.5 | 44.4 | -4.11 | 4.35 | 1.06 |
| *EBI3* | up | Full reversal | 0.000 | 0.660 | 0.016 | 0.000 | 0.0 | 32.3 | 1.6 | 0.0 | 3.83 | -3.42 | 0.89 |
| *IL12B* | up | Full reversal | 0.000 | 0.481 | 0.000 | 0.000 | 0.0 | 12.6 | 0.0 | 0.0 | 3.41 | -3.41 | 1.00 |
| *IFIT1* | up | Full reversal | 0.000 | 0.475 | 0.000 | 0.008 | 0.0 | 22.8 | 0.0 | 0.6 | 3.39 | -3.39 | 1.00 |
| *CCR2* | up | Full reversal | 0.028 | 0.765 | 0.049 | 0.080 | 1.9 | 32.6 | 3.3 | 5.9 | 3.38 | -3.04 | 0.90 |
| *OLIG1* | up | Full reversal | 0.005 | 0.477 | 0.033 | 0.029 | 0.5 | 23.6 | 1.6 | 2.3 | 3.27 | -2.67 | 0.82 |
| *ETV3L* | up | Full reversal | 0.000 | 0.428 | 0.016 | 0.002 | 0.0 | 31.1 | 1.6 | 0.2 | 3.26 | -2.85 | 0.87 |
| *MITA1* | up | Full reversal | 0.000 | 0.420 | 0.016 | 0.002 | 0.0 | 27.1 | 1.6 | 0.2 | 3.23 | -2.82 | 0.87 |
| *MGLL* | up | Full reversal | 0.000 | 0.370 | 0.016 | 0.011 | 0.0 | 22.2 | 1.6 | 1.0 | 3.07 | -2.66 | 0.87 |
| *HAMP* | up | Full reversal | 0.000 | 0.273 | 0.000 | 0.006 | 0.0 | 12.6 | 0.0 | 0.3 | 2.69 | -2.69 | 1.00 |
| *MIR155HG* | up | Full reversal | 0.000 | 0.257 | 0.016 | 0.005 | 0.0 | 15.9 | 1.6 | 0.3 | 2.62 | -2.21 | 0.84 |
| *IL10* | up | Full reversal | 0.014 | 0.318 | 0.000 | 0.029 | 0.9 | 15.9 | 0.0 | 2.9 | 2.52 | -2.88 | 1.14 |
| *IFI35* | up | Full reversal | 0.000 | 0.226 | 0.000 | 0.016 | 0.0 | 17.1 | 0.0 | 1.6 | 2.46 | -2.46 | 1.00 |
| *CCL23* | up | Full reversal | 0.000 | 0.224 | 0.000 | 0.002 | 0.0 | 14.1 | 0.0 | 0.2 | 2.46 | -2.46 | 1.00 |
| *IL1R1* | down | Full reversal | 0.206 | 0.001 | 0.197 | 0.159 | 12.1 | 0.1 | 8.2 | 11.1 | -2.31 | 2.26 | 0.98 |
| *ENSG00000284633* | up | Full reversal | 0.000 | 0.157 | 0.016 | 0.000 | 0.0 | 12.1 | 1.6 | 0.0 | 2.05 | -1.64 | 0.80 |
| *ANTXR2* | down | Full reversal | 0.192 | 0.048 | 0.180 | 0.235 | 15.4 | 3.8 | 9.8 | 18.6 | -1.29 | 1.23 | 0.95 |
| *HSPA4L* | down | Reversed, but RvD2 alone also changes it | 0.570 | 0.003 | 0.525 | 0.206 | 20.6 | 0.1 | 19.7 | 12.4 | -3.55 | 3.44 | 0.97 |
| *SLAMF7* | up | Partial reversal | 0.234 | 10.952 | 1.246 | 0.108 | 21.0 | 96.4 | 49.2 | 10.3 | 5.28 | -3.09 | 0.58 |
| *MMP14* | up | Partial reversal | 0.009 | 2.190 | 0.279 | 0.023 | 0.5 | 65.1 | 9.8 | 1.9 | 5.24 | -2.77 | 0.53 |
| *TNIP3* | up | Partial reversal | 0.000 | 1.783 | 0.066 | 0.000 | 0.0 | 46.7 | 1.6 | 0.0 | 5.20 | -3.99 | 0.77 |
| *KCNJ2* | up | Partial reversal | 0.000 | 0.886 | 0.066 | 0.003 | 0.0 | 34.7 | 6.6 | 0.2 | 4.23 | -3.02 | 0.71 |
| *SIPA1L2* | down | Partial reversal | 0.542 | 0.003 | 0.262 | 0.428 | 26.2 | 0.3 | 13.1 | 28.1 | -3.47 | 2.55 | 0.73 |
| *CCM2L* | up | Partial reversal | 0.000 | 0.413 | 0.049 | 0.002 | 0.0 | 25.3 | 3.3 | 0.2 | 3.21 | -2.22 | 0.69 |

| Gene | Direction in LPS | Response class | Mean expr. Untreated | Mean expr. LPS | Mean expr. LPS + RvD2 | Mean expr. RvD2 | % cells Untreated | % cells LPS | % cells LPS + RvD2 | % cells RvD2 | log2 LPS vs Untreated | log2 LPS + RvD2 vs LPS | Reversal index |
|---|---|---|---|---|---|---|---|---|---|---|---|---|---|
| *NR4A3* | down | Partial reversal | 0.439 | 0.008 | 0.197 | 0.273 | 20.6 | 0.4 | 6.6 | 13.8 | -3.08 | 2.09 | 0.68 |
| *LPL* | up | Partial reversal | 0.000 | 0.306 | 0.049 | 0.002 | 0.0 | 10.4 | 3.3 | 0.2 | 2.83 | -1.84 | 0.65 |
| *SGPP2* | up | Partial reversal | 0.000 | 0.260 | 0.066 | 0.000 | 0.0 | 15.3 | 3.3 | 0.0 | 2.63 | -1.42 | 0.54 |
| *TSHZ1* | down | Partial reversal | 0.252 | 0.003 | 0.098 | 0.293 | 13.1 | 0.1 | 4.9 | 18.5 | -2.51 | 1.49 | 0.59 |
| *CD274* | up | Partial reversal | 0.000 | 0.212 | 0.033 | 0.000 | 0.0 | 14.0 | 1.6 | 0.0 | 2.39 | -1.66 | 0.70 |
| *CCL5* | up | Partial reversal | 0.000 | 0.208 | 0.033 | 0.003 | 0.0 | 11.2 | 3.3 | 0.3 | 2.37 | -1.64 | 0.69 |
| *SNRNP48* | down | Partial reversal | 0.262 | 0.019 | 0.180 | 0.330 | 11.7 | 1.4 | 6.6 | 20.1 | -2.17 | 1.74 | 0.80 |
| *LAMP3* | up | Partial reversal | 0.000 | 0.173 | 0.033 | 0.000 | 0.0 | 10.6 | 3.3 | 0.0 | 2.16 | -1.43 | 0.66 |
| *EREG* | none | RvD2-induced | 0.159 | 0.121 | 2.328 | 0.299 | 6.5 | 5.0 | 32.8 | 14.8 | -0.29 | 3.80 | |
